# Characterization of Halotolerant Yeasts as Platforms for Sustainable, High-salinity Industrial Fermentation

**DOI:** 10.64898/2026.11.29.768976

**Authors:** Malik Resheidat, Sergio Garcia Echauri, Jae-Won Oh, Jose L. Avalos

**Affiliations:** Department of Chemical and Biological Engineering, Princeton University, 35 Ivy Lane, Princeton, 08544, New Jersey, United States.; Omenn-Darling Bioengineering Institute, Princeton University, 35 Ivy Lane, Princeton, 08544, New Jersey, United States.; Andlinger Center for Energy and the Environment, Princeton University, 86 Olden Street, Princeton, 08544, New Jersey, United States.

**Keywords:** Halotolerance, Halotolerant yeast, Biofuels, Seaweed biomass, Algal biomass, Lignocellulosic biomass, Industrial fermentation, Alginate, Fucoidan, Laminarin, Xylose, Cellobioise, Non-conventional yeast, Non-*Saccharomyces*

## Abstract

Biomanufacturing plays a vital role in chemical production. Using seawater and other high-salinity waste streams for microbial fermentation increases the economic viability and environmental sustainability of these processes. Conventional yeasts, such as *Saccharomyces cerevisiae* used in biofuel production, are not suitable for high-salinity environments. Therefore, developing novel salt-tolerant (halotolerant) yeasts for industrial applications offers great opportunities. In this work, we characterize over 80 halotolerant yeast strains for utilization of sugars derived from corn and next-generation lignocellulosic/algal biomass. Based on growth performance in different carbon sources and increasing salt concentrations, a narrowed selection of yeasts were further characterized for their ability to grow and produce ethanol at high-salinities. This led to the identification of strains with growth rates and ethanol yields comparable to *S. cerevisiae* in freshwater glucose media. We found these yeasts to be more salt-tolerant than the well-characterized halotolerant yeast *Debaryomyces hansenii* NRRL Y-7426. Additionally, we provide evidence supporting assimilation of fucose, fucoidan, and alginate by multiple different species, all of which are unreported in literature. Thus, this work establishes the potential of uncharacterized halotolerant yeasts for development into industrial hosts for sustainable, high-salinity fermentation.

## Introduction

Industrial fermentation processes which produce fuels, chemicals, and pharmaceuticals are freshwater-intensive [1–6]. Demand for freshwater spans manufacturing, agriculture, and human consumption while seawater remains abundant, cheap, and largely underutilized [7–9]. Therefore, replacing freshwater with seawater in fermentation improves sustainability and economic viability. Using seawater is particularly advantageous for ethanol production because it is a 100 billion dollar industry with heavy freshwater usage [10–12]. Post-fermentation, high-protein animal feed produced from spent yeast cells would require less mineral supplementation if seawater was used [13–16]. Minerals and other micronutrients in seawater may potentially reduce the need for nutrient additives to fermentation media [17, 18]. Similarly, high-salinity wastewater streams, such as desalination brine, offer similar opportunities [19]. High-salinity fermentation has the additional advantage of reducing microbial contamination and thus the costs of maintaining sterile processes [20–23]. Despite these discussed benefits, traditionally used microbial chassis are incompatible with high-salinity conditions, therefore, specialized microbes are required to fully realize this potential.

Halotolerant (salt-tolerant) yeasts are attractive candidates for high-salinity fermentation. Some can survive and even thrive with 30% w/v salt concentration in the environment [24, 25]. They possess diverse halotolerance mechanisms, including Na^+^ transport up-regulation, plasma membrane fluidity modulation, and compatible osmolyte biosynthesis [24–27]. On the other hand, conventional hosts like *Saccharomyces cerevisiae* and *Komagataella phaffii* are far less adapted to high-salt environments. Alongside robust growth at high-salinity, halotolerant yeasts offer additional advantages. These species are often multi-stress tolerant, making them robust to other stresses and harsh processing conditions such as high ethanol or glucose concentrations, fermentation inhibitors, or low pH [28, 29]. Halotolerant yeasts also have biotechnological potential, and those that have been engineered do rival or even surpass *S. cerevisiae* platforms [30, 31]. Other halotolerant microbes, such as bacteria, have been subject of much previous research. Some halotolerant yeasts, such as *Debaryomyces hansenii*, *Hortaea werneckii*, and *Pichia kudriavzevii* [32–34], have been studied, but there remain many species less explored for their halotolerant capabilities. Without well-characterized phenotypes, choosing a halotolerant chassis for high-salinity fermentation becomes challenging. Strain characterization is especially pertinent when native phenotypes, such as metabolism, are desirable for a particular conversion process.

Halotolerant yeasts have been isolated from various environments, indicating they may have diverse metabolisms which could be leveraged for next-generation fuel and chemical production, particularly from lignocellulosic or algal feedstocks. Advantages of next-generation biomass include reducing carbon emissions, land use, and freshwater footprint of microbial biomanufacturing [35–37], as well as defusing concerns regarding competition with food production [38]. To use these feedstocks, polysaccharides must be converted to simpler sugars enzymatically or thermochemically. Because cellulose and hemicellulose are major components of lignocellulosic biomass, the ability of strains to assimilate and convert xylose and cellobiose, in addition to glucose, is particularly valuable [39]. Metabolism of these substrates has been studied in non-conventional yeasts (Fig. 1a) such as *Scheffersomyces stipitis* [40]. In many species, cellobiose hydrolysis (intra- or extracellular) yields two glucose molecules which feed into glycolysis [41]. Separately, xylose can be reduced to xylitol and then oxidized to xylulose before entering the pentose phosphate pathway (PPP) [42, 43]. Xylulose can also be produced from xylose via xylose isomerase in bacteria and certain fungi, but has not been reported in yeast [44–46]. Algal feedstocks, such as seaweeds, are of growing interest due to their high abundance, improvements in cultivation costs and automation [47–50], as well as brown macroalgae blooms around the globe [51]. Algal biomass extracts and hydrolysates contain a wide variety of sugars, such as glucose, xylose, galactose, fucose, mannuronate, guluronate, and 4-deoxy-L-erythro-5-hexoseulose uronate [52]. However, metabolism of many monosaccharides and polysaccharides, particularly those unique to algae, have not been described in yeast, posing fundamental biochemical questions and barriers to metabolic engineering.

**Fig. 1.**
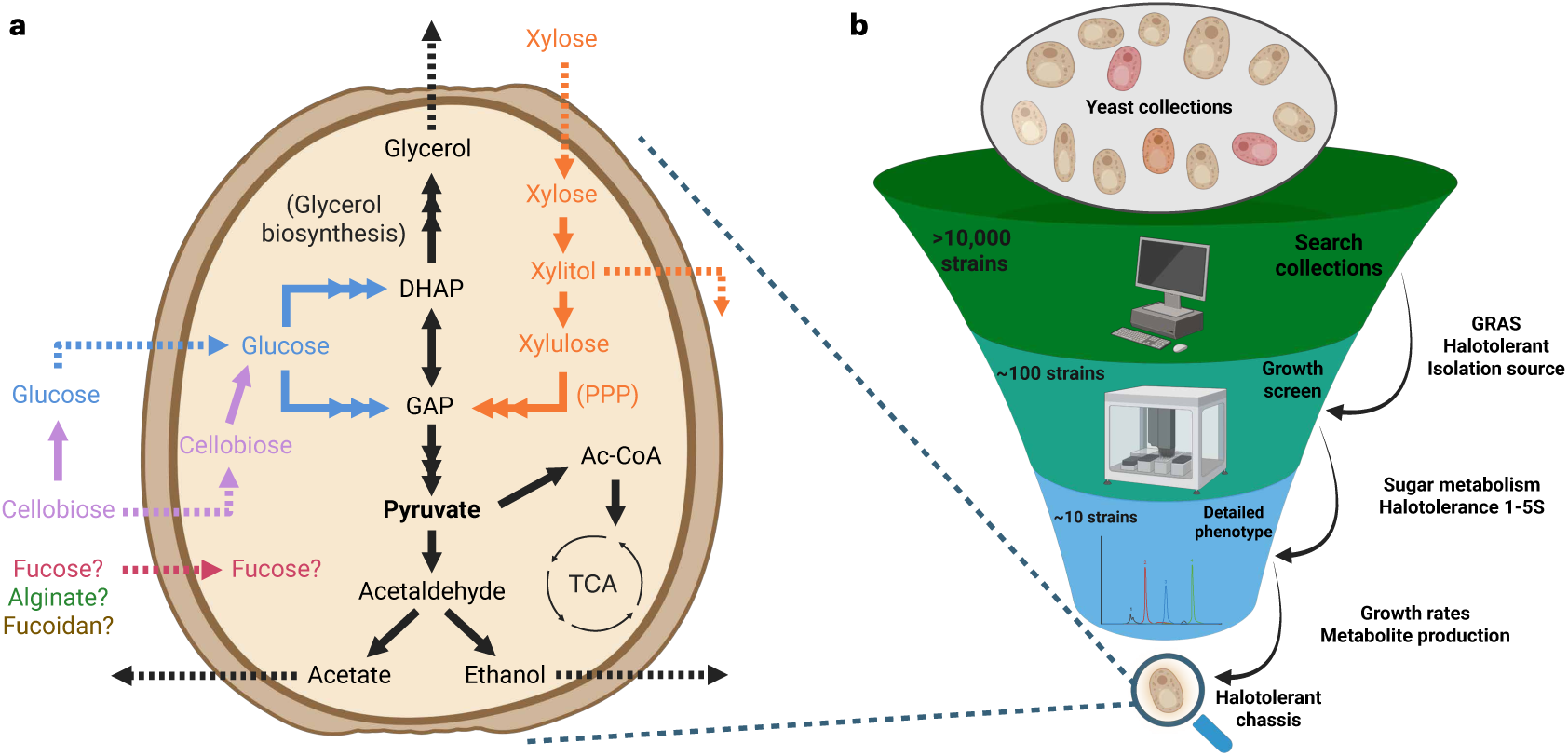
Illustration depicting the screening strategy and its goal. (a) Simplified native metabolic pathways in a hypothetical halotolerant yeast that metabolizes carbon sources found in lignocellulosic or algal biomass. Shown pathways are based on known yeast metabolisms. Some phosphorylation steps and phosphorylated metabolites are omitted and reversibility of reactions is not addressed; only key transformations are shown. Black text and arrows show general metabolism while other colors indicate pathways specific to a particular carbon source: blue, glucose; orange, xylose; purple, cellobiose. Dashed lines indicate transport of a metabolite while solid lines indicate chemical reactions. Question marks denote carbon source metabolisms not yet elucidated in any yeast species. Pentose phosphate pathway is abbreviated as PPP, acetyl-coenzyme A as acetyl-coA, dihydroxyacetone phsophate as DHAP, and glyceraldehyde 3-phosphate as GAP. (b) Screening criteria and stages. Approximate number of strains at each level of screening are shown. Text on the right describes approach and workflow used to select strains at each screening stage. Briefly, we searched through yeast collections and selected strains reported as halotolerant or likely to be halotolerant based on isolation source. Strains were also required to be generally recognized as safe (GRAS). These were then ranked based on performance in a growth screen. A smaller selection of these strains were further characterized phenotypically.

In this work, we screened 82 halotolerant yeasts from U.S. microbial culture collections to identify strong candidates with potential for industrial high-salinity bioproduction. To evaluate all of these yeast candidates, we implemented a streamlined screening strategy involving automated liquid handling (Fig. 1b). We initially generated an extensive combinatorial space by evaluating each strain’s ability to grow in various high-salinity media compositions and metabolize different carbon sources. Our approach enabled an initial broad strain characterization resulting in clear top-performers for additional experimentation. We provide growth data supporting assimilation of fucose, alginate, and fucoidan by multiple different yeast species, all which are relatively unreported and understudied compared to bacterial pathways. Additionally, we found several yeasts that are more halotolerant than the well-characterized *D. hansenii*. We also found that some strains produce ethanol at high-salinity from various carbon sources with titers and yields comparable to glucose fermentation by *S. cerevisiae* in freshwater-salinity media. These phenotypes, previously only partially or not characterized, make these halotolerant yeasts promising candidates for future development as microbial chassis for industrial high-salinity bioprocesses.

## Materials & Methods

### Chemicals and Reagents

Unless otherwise noted, all chemicals were purchased from Sigma-Aldrich and all monosaccharides are the D-enantiomer. Glycerol was purchased from Research Products International, L-fucose from Ambeed Incorporated, laminarin (from *Eisenia bicyclis*) and fucoidan (from *Sargassum* species) from Biosynth. Alginate was used in the form of alginic acid sodium salt from Sigma-Aldrich (cat: 180947). Bacto™ Yeast Extract and Bacto™ Peptone were from Thermo Fisher Scientific.

### Yeast strain selection and sourcing

Yeast strains were ordered from the U.S. Department of Agriculture ARS Culture Collection (NRRL) and American Type Culture Collection (ATCC). Along with non-pathogenicity and generally recognized as safe (GRAS) classification, selection criteria included isolation from salty or marine environments or reported halotolerance or halophilicty phenotypes. Strains were received either as slants or lyophilized powder. Once reconstituted, strains were streaked out on YPD agar plates, containing 1% w/v yeast extract, 2% w/v peptone, 2% glucose, and 0.015% w/v L-tryptophan (YPD) with 2% yeast agar. Plates were then incubated at 30°C for up to one week depending on strain growth. Sterile wooden applicators (Puritan) were used to transfer colonies from plates to overnights in 10 mL of YPD liquid media in 50 mL CellTreat Centrifuge Tubes. These were incubated up to four days at 30°C on an orbital shaker (Eppendorf New Brunswick Innova 2300). Grown yeast cultures were used to make glycerol stocks and stored at -80 °C until further use.

### High-throughput Screening

Yeast collection strains were organized in a 96-well plate library. To make the library, glycerol stocks were streaked out on YPD plates and incubated at 30°C for up to one week depending on strain growth. Sterile wooden applicators (Puritan) were used to transfer colonies on plates to make overnights in liquid media. Overnights were grown in 50 mL conical tubes at 30°C on an orbital shaker (Eppendorf New Brunswick Innova 2300) for at least 16 hours in 10 mL of YPD. Slow-growing strains were left for as long as 60 hours and, if necessary, were centrifuged (Thermo Fischer Scientific ST16R) to concentrate cells. After visible growth, 10 mL of autoclaved 60% glycerol (made from pure glycerol and DI water) was added to each conical tube; the tubes were gently shaken horizontally. Strains with added glycerol were sterilely transferred to 2 mL deep 96-well plates with v-bottom (CellTreat). These deep well plates were subsequently used to distribute strains manually into multiple 96-well plates (CellTreat) with each well containing exactly one strain and all plates identical to one another. Formatted 96-well plates were stored at -80°C. Before downstream use, plates were thawed completely at room temperature.

For subsequent use, 8× stocks of (NH_4_)_2_SO_4_, K_2_HPO_4_, and salt mix were made. In-house synthetic (ISM) minimal media were made in 50 mL conical tubes (CellTreat) by adding 8× stocks, adding solid carbon source, adding DI water, and vortexing. Final concentrations were 76 mM (NH_4_)_2_ SO_4_, 1.4 mM K_2_HPO_4_, and 2% w/v carbon source unless otherwise noted. Media with added salt mix equivalent to the salinity of the ocean (1S) had 464 mM NaCl, 12 mM MgCl_2_*·*6 H_2_O, 14 mM MgSO_4_*·*7 H_2_O, 10 mM KCl, and 0.83 mM NaBr. Media with two equivalents of ocean salinity (2S) had two times the concentration of salt mix; similarly for three (3S) and (5S) equivalents. All media were adjusted to pH 7.0 using NaOH and a pH meter (Mettler-Toledo). Media was filter sterilized using 0.45 micron syringe filters (Cole-Parmer). Due to viscosity and solubility, Media containing polysaccharides, laminarin, fucoidan, and alginate, had final concentrations of 0.25, 0.25, and 1% w/v carbon source respectively. Media containing multiple carbon sources had the previously mentioned concentrations. Laminarin and fucoidan media were made from a 1% stock that was filtered and alginate media were made using a 2% alginate stock sterilized by autoclave. To make rich media, YPD was made as previously described. Marine broth was made with 3.74% w/v of marine broth powder and 2% glucose.

Commercial seawater media was comprised of multiple different base compositions: real Atlantic seawater, artificial seawater, instant ocean, and classic sea salt. These were then combined with glucose (to final 2%) or nitrogen and phosphate (to final concentrations as in ISM above) in a combinatorial way (see Table 2 and Supplementary Table S1). Real Atlantic seawater (Carolina Biological Supply) was stored at 4°C until use. To make a real Atlantic seawater at two times salinity, we concentrated it down (two times based on volume and before adding glucose, nitrogen, and phosphate) using a rotovap (Buchi rotovap with V-100 vacuum pump), and concentrating it any further resulted in precipitation. Artificial seawater was manually (Modified Artificial Seawater Medium recipe from UTEX Culture Collection of Algae) but without the soilwater component. Briefly, an 8× salts stock, tricine, metal, and vitamin solutions were made. These were combined appropriately to make a solution with one equivalent ocean salinity. Higher salinities were made by increasing the amount of salt stock added only. This media composition contains many trace nutrients, including nitrogen and phosphate sources, so we did not vary glucose, nitrogen, and phosphate added as we did with other media. Instant Ocean^®^ Sea Salt was purchased from Instant Ocean. Instant Ocean media at one times the salinity of seawater (Instant Oceaan 1S) were made with final concentrations of 3.5% of Instant Ocean Sea Salt and combinatorially with glucose, nitrogen, and phosphate concentrations mentioned prior; increasing salinity by adding more Instant Ocean Sea Salt resulted in insolubility. Tropic Marin^®^ Classic Sea Salt was purchased from Tropic Marin^®^. Classic sea salt media were made with final concentrations of 4% Tropic Marin^®^ Classic Sea Salt and combinatorial nutrients and mentioned before. Media at 2S was made in the same way but with 8% Tropic Marin^®^ Classic Sea Salt.

Screening strains had automated and manual components (Supplementary Fig. S1). An Opentrons Flex (OTF) equipped with Flex 8-Channel 5-1000 *µ*L Pipette and Flex Gripper were used for liquid handling. For sterilization, a Coospider UV lamp was placed inside the OTF and turned on for 30 minutes before using the machine. For compatibility with the automation system, different media were transferred to 12-column 15 mL deep well plates (NEST Scientific USA). The OTF filled up to thirty-six 96-well plates during one run. Each plate consisted of one media-type across all 96 wells with 100 *µ*L per well. After OTF finished, well plates were removed from the system. Manually, autoclaved disposable plastic 96-pin replicators (eCon Lab Supply) were used to transfer cells from a thawed, formatted 96-well plate to the 96-well plates with media. One replicator was used per well plate inoculated. Each well plate was sealed with a sterile plate film (Excel Scientific) pressed on with a roller. Plates were incubated for 80 hours at 30°C without shaking. After incubation, plates were mixed at 1000 RPM for 1 minute using a plate mixer (Eppendorf ThermoMixer C), unsealed, and read for absorbance values at 600 nm using a Tecan Infinite^®^ 200 Pro FPlex.

To rank strains, we used a simple qualitative scoring system. To account for carryover growth, a strain was only considered to have grown in a carbon source if its final OD_600_ was at least 1.5 times higher than its final OD_600_ in media without a carbon source. Strains were then assigned a “+” if OD_600_ reached 0.1, a “++” if OD_600_ reached 3, “+++” if OD_600_ reached 6, and “-” otherwise. In scoring, these corresponded to one, five, and ten points respectively, reflecting a weighting scheme that biases exceptionally performing specialized strains rather than broadly flexible ones. Using these points, subscores were calculated by assigning different scoring weights to media. For example, if a strain grew to a final OD_600_ of 5 in a media with scoring weight 10, then that combination received a score of 50. A strain’s score was then the sum of these combinations which obviously varies depending on the media weights. These weights across media were required to add up to 100, and the different weights used for subscores can be found in Supplementary Table S2. The overall score and rank used equal weight for all media, excluding rich media (YPD and Marine Broth) and CSM media which lacked nutrients (either missing glucose or missing nitrogen/phosphate). This overall score was used to rank all strains and is reflected in the ordering of Tables 1 and 2.

**Table 1.**
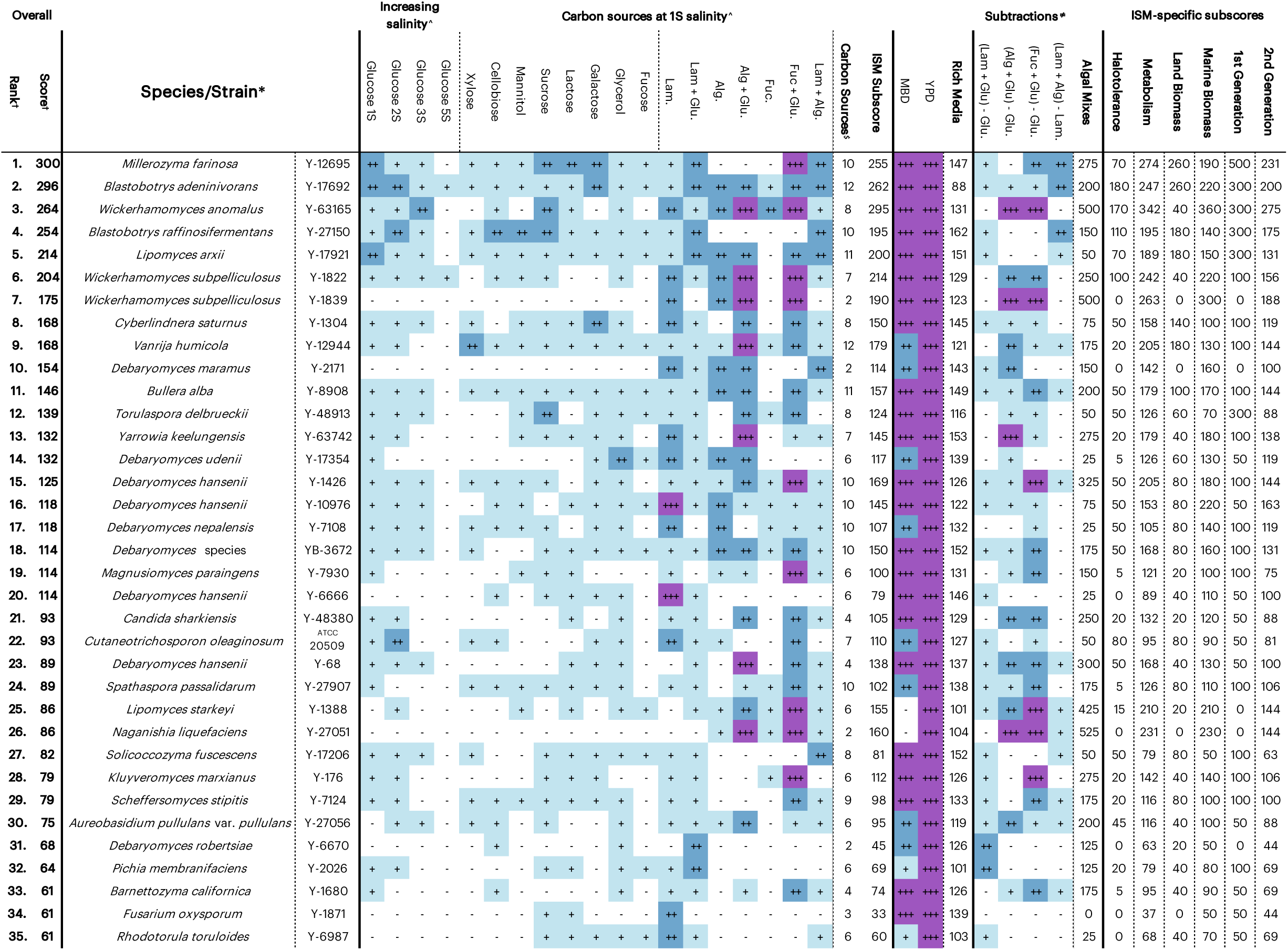
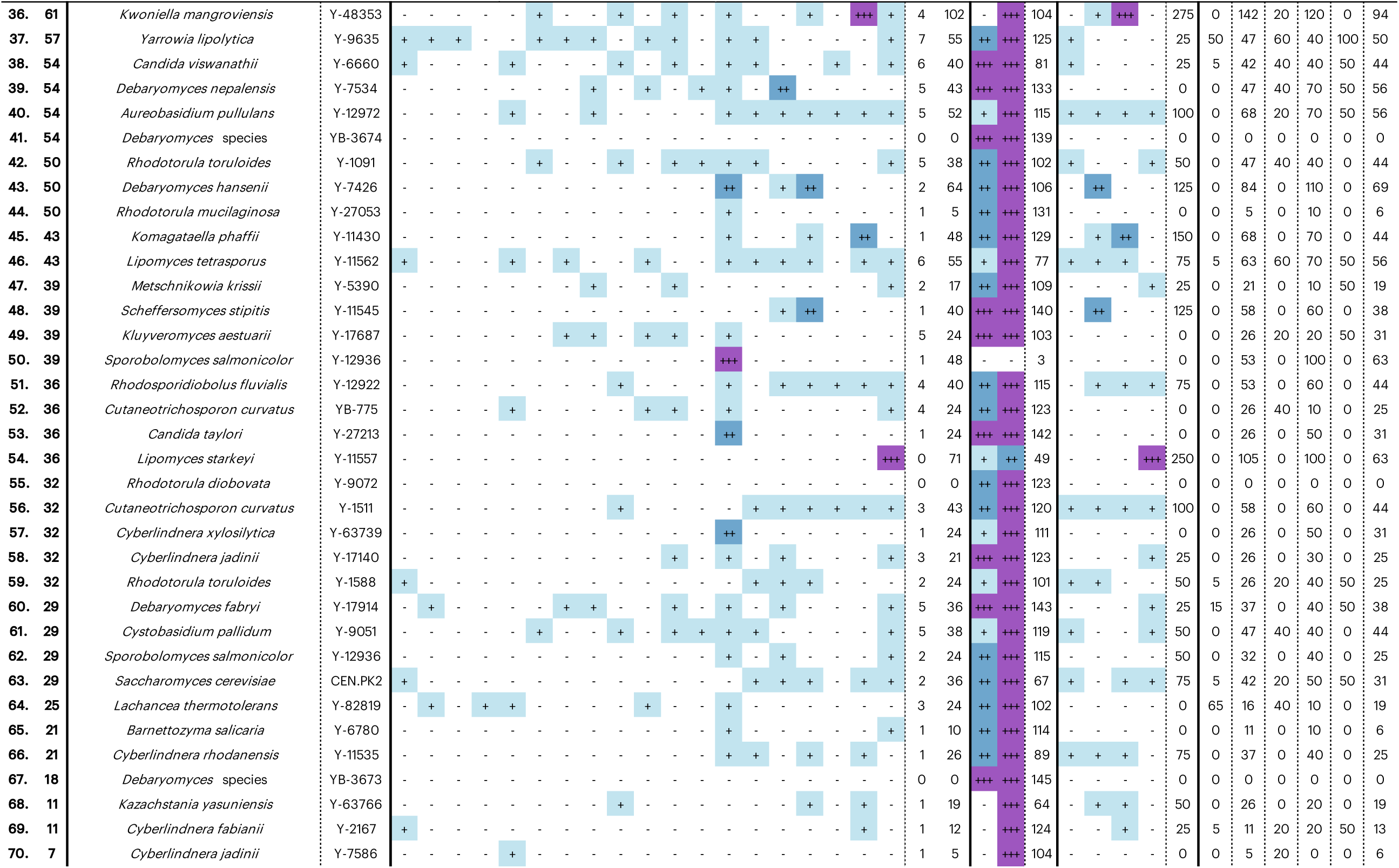
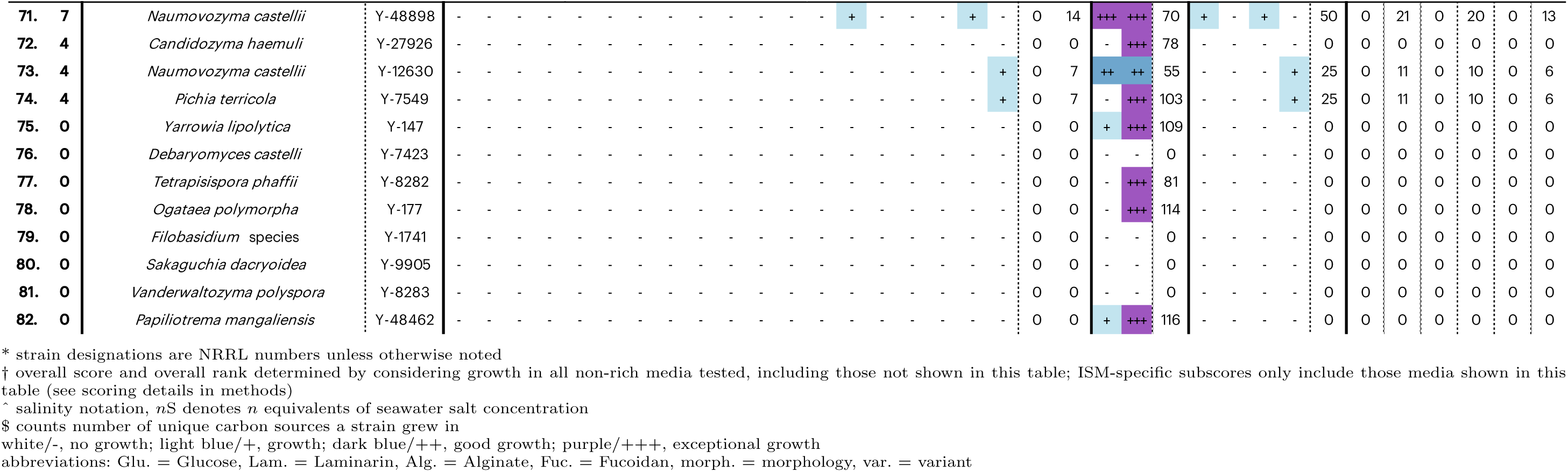
In-house synthetic seawater minimal media high-throughput screening results.

| **Overall** |  |  |  | **Increasing salinity<sup>^</sup>** |  |  |  | **Carbon sources at 1S salinity<sup>^</sup>** |  |  |  |  |  |  |  |  |  |  |  |  |  |  |  |  |  |  |  | **Subtractions<sup>≠</sup>** |  |  |  |  | **ISM-specific subscores** |  |  |  |  |  |
| **Rank<sup>†</sup>** | **Score<sup>†</sup>** | **Species/Strain\*** |  | Glucose 1S | Glucose 2S | Glucose 3S | Glucose 5S | Xylose | Cellobiose | Mannitol | Sucrose | Lactose | Galactose | Glycerol | Fucose | Lam. | Lam + Glu. | Alg. | Alg + Glu. | Fuc. | Fuc + Glu. | Lam + Alg. | **Carbon Sources<sup>\$</sup>** | **ISM Subscore** | MBD | YPD | **Rich Media** | (Lam + Glu) - Glu. | (Alg + Glu) - Glu. | (Fuc + Glu) - Glu. | (Lam + Alg) - Lam. | **Algal Mixes** | **Halotolerance** | **Metabolism** | **Land Biomass** | **Marine Biomass** | **1st Generation** | **2nd Generation** |
|---|---|---|---|---|---|---|---|---|---|---|---|---|---|---|---|---|---|---|---|---|---|---|---|---|---|---|---|---|---|---|---|---|---|---|---|---|---|---|
| **1.** | **300** | *Millerozyma farinosa* | Y-12695 | ++ | + | + | - | + | + | + | ++ | ++ | ++ | + | + | + | ++ | - | - | - | +++ | ++ | 10 | 255 | +++ | +++ | 147 | + | - | ++ | ++ | 275 | 70 | 274 | 260 | 190 | 500 | 231 |
| **2.** | **296** | *Blastobotrys adeninivorans* | Y-17692 | ++ | ++ | + | + | + | + | + | + | + | ++ | + | + | + | ++ | ++ | ++ | + | ++ | ++ | 12 | 262 | +++ | +++ | 88 | + | + | + | ++ | 200 | 180 | 247 | 260 | 220 | 300 | 200 |
| **3.** | **264** | *Wickerhamomyces anomalus* | Y-63165 | + | + | ++ | - | - | + | - | ++ | + | - | + | - | ++ | + | ++ | +++ | ++ | +++ | + | 8 | 295 | +++ | +++ | 131 | - | +++ | +++ | - | 500 | 170 | 342 | 40 | 360 | 300 | 275 |
| **4.** | **254** | *Blastobotrys raffinosifermentans* | Y-27150 | + | ++ | + | - | + | ++ | ++ | ++ | + | + | + | + | + | ++ | - | - | - | - | ++ | 10 | 195 | +++ | +++ | 162 | + | - | - | ++ | 150 | 110 | 195 | 180 | 140 | 300 | 175 |
| **5.** | **214** | *Lipomyces arxii* | Y-17921 | ++ | + | + | - | + | + | + | + | + | + | + | + | + | ++ | ++ | ++ | - | ++ | ++ | 11 | 200 | +++ | +++ | 151 | + | - | - | + | 50 | 70 | 189 | 180 | 150 | 300 | 131 |
| **6.** | **204** | *Wickerhamomyces subpelliculosus* | Y-1822 | + | + | + | + | - | + | + | + | - | - | + | - | ++ | + | ++ | +++ | - | +++ | + | 7 | 214 | +++ | +++ | 129 | - | ++ | ++ | - | 250 | 100 | 242 | 40 | 220 | 100 | 156 |
| **7.** | **175** | *Wickerhamomyces subpelliculosus* | Y-1839 | - | - | - | - | - | - | - | - | - | - | - | - | ++ | - | ++ | +++ | - | +++ | - | 2 | 190 | +++ | +++ | 123 | - | +++ | +++ | - | 500 | 0 | 263 | 0 | 300 | 0 | 188 |
| **8.** | **168** | *Cyberlindnera saturnus* | Y-1304 | + | + | + | - | + | - | + | + | + | ++ | + | - | ++ | + | - | ++ | - | ++ | + | 8 | 150 | +++ | +++ | 145 | + | + | + | - | 75 | 50 | 158 | 140 | 100 | 100 | 119 |
| **9.** | **168** | *Vanrija humicola* | Y-12944 | + | + | - | - | ++ | + | + | + | + | + | + | + | + | + | + | +++ | + | ++ | + | 12 | 179 | ++ | +++ | 121 | - | ++ | + | + | 175 | 20 | 205 | 180 | 130 | 100 | 144 |
| **10.** | **154** | *Debaryomyces maramus* | Y-2171 | - | - | - | - | - | - | - | - | - | - | - | - | ++ | + | ++ | ++ | - | - | ++ | 2 | 114 | ++ | +++ | 143 | + | ++ | - | - | 150 | 0 | 142 | 0 | 160 | 0 | 100 |
| **11.** | **146** | *Bullera alba* | Y-8908 | + | + | + | - | + | + | + | + | + | + | + | + | + | + | ++ | ++ | - | ++ | + | 11 | 157 | +++ | +++ | 149 | + | + | ++ | + | 200 | 50 | 179 | 100 | 170 | 100 | 144 |
| **12.** | **139** | *Torulaspora delbrueckii* | Y-48913 | + | + | + | - | - | - | + | ++ | - | + | + | + | + | + | - | ++ | + | ++ | - | 8 | 124 | +++ | +++ | 116 | - | + | + | - | 50 | 50 | 126 | 60 | 70 | 300 | 88 |
| **13.** | **132** | *Yarrowia keelungensis* | Y-63742 | + | + | - | - | - | - | + | + | + | + | + | - | ++ | + | - | +++ | - | + | + | 7 | 145 | +++ | +++ | 153 | - | +++ | + | - | 275 | 20 | 179 | 40 | 180 | 100 | 138 |
| **14.** | **132** | *Debaryomyces udenii* | Y-17354 | + | - | - | - | - | - | - | - | - | + | ++ | + | ++ | + | ++ | ++ | - | - | - | 6 | 117 | ++ | +++ | 139 | - | + | - | - | 25 | 5 | 126 | 60 | 130 | 50 | 119 |
| **15.** | **125** | *Debaryomyces hansenii* | Y-1426 | + | + | + | - | + | + | + | + | - | + | + | - | + | + | + | ++ | + | +++ | + | 10 | 169 | +++ | +++ | 126 | + | + | +++ | + | 325 | 50 | 205 | 80 | 180 | 100 | 144 |
| **16.** | **118** | *Debaryomyces hansenii* | Y-10976 | + | + | + | - | - | + | + | - | + | + | + | + | +++ | + | ++ | + | + | + | + | 10 | 145 | +++ | +++ | 122 | + | + | + | - | 75 | 50 | 153 | 80 | 220 | 50 | 163 |
| **17.** | **118** | *Debaryomyces nepalensis* | Y-7108 | + | + | + | - | + | + | + | + | - | + | + | - | ++ | - | ++ | - | + | + | + | 10 | 107 | ++ | +++ | 132 | - | - | + | - | 25 | 50 | 105 | 80 | 140 | 100 | 119 |
| **18.** | **114** | *Debaryomyces* species | YB-3672 | + | + | + | - | + | - | - | + | + | + | + | + | + | + | ++ | ++ | + | ++ | + | 10 | 150 | +++ | +++ | 152 | + | + | ++ | - | 175 | 50 | 168 | 80 | 160 | 100 | 131 |
| **19.** | **114** | *Magnusiomyces paraingens* | Y-7930 | + | - | - | - | - | - | + | + | + | - | - | - | + | - | + | + | - | +++ | + | 6 | 100 | +++ | +++ | 131 | - | + | ++ | - | 150 | 5 | 121 | 20 | 100 | 100 | 75 |
| **20.** | **114** | *Debaryomyces hansenii* | Y-6666 | - | - | - | - | - | + | - | + | + | + | + | - | +++ | + | - | - | - | - | - | 6 | 79 | +++ | +++ | 146 | + | - | - | - | 25 | 0 | 89 | 40 | 110 | 50 | 100 |
| **21.** | **93** | *Candida sharkiensis* | Y-48380 | + | + | - | - | - | - | - | - | + | - | + | - | + | + | - | ++ | - | ++ | + | 4 | 105 | +++ | +++ | 129 | - | ++ | ++ | - | 250 | 20 | 132 | 20 | 120 | 50 | 88 |
| **22.** | **93** | *Cutaneotrichosporon oleaginosum* | ATCC 20509 | + | ++ | - | - | + | + | - | - | - | + | + | - | ++ | + | + | - | - | ++ | - | 7 | 110 | ++ | +++ | 127 | + | - | + | - | 50 | 80 | 95 | 80 | 90 | 50 | 81 |
| **23.** | **89** | *Debaryomyces hansenii* | Y-68 | + | + | + | - | - | - | - | - | + | + | + | - | - | + | - | +++ | - | ++ | + | 4 | 138 | +++ | +++ | 137 | + | ++ | ++ | + | 300 | 50 | 168 | 40 | 130 | 50 | 100 |
| **24.** | **89** | *Spathaspora passalidarum* | Y-27907 | + | - | - | - | + | + | + | + | + | + | + | - | + | + | - | + | + | ++ | + | 10 | 102 | ++ | +++ | 138 | + | + | ++ | - | 175 | 5 | 126 | 80 | 110 | 100 | 106 |
| **25.** | **86** | *Lipomyces starkeyi* | Y-1388 | - | + | - | - | - | - | + | - | + | - | + | + | - | + | + | ++ | + | +++ | + | 6 | 155 | - | +++ | 101 | + | ++ | +++ | + | 425 | 15 | 210 | 20 | 210 | 0 | 144 |
| **26.** | **86** | *Naganishia liquefaciens* | Y-27051 | - | - | - | - | - | - | - | - | - | - | - | - | - | - | + | +++ | + | +++ | + | 2 | 160 | - | +++ | 104 | - | +++ | +++ | + | 525 | 0 | 231 | 0 | 230 | 0 | 144 |
| **27.** | **82** | *Solicoccozyma fuscescens* | Y-17206 | + | + | + | - | + | - | - | + | + | + | + | + | + | + | - | - | - | - | ++ | 8 | 81 | +++ | +++ | 152 | + | - | - | + | 50 | 50 | 79 | 80 | 50 | 100 | 63 |
| **28.** | **79** | *Kluyveromyces marxianus* | Y-176 | + | + | - | - | - | - | - | + | + | + | - | - | + | + | - | - | + | +++ | - | 6 | 112 | +++ | +++ | 126 | + | - | +++ | - | 275 | 20 | 142 | 40 | 140 | 100 | 106 |
| **29.** | **79** | *Scheffersomyces stipitis* | Y-7124 | + | + | - | - | + | + | + | + | + | + | + | - | + | + | - | - | - | ++ | + | 9 | 98 | +++ | +++ | 133 | + | - | ++ | + | 175 | 20 | 116 | 80 | 100 | 100 | 100 |
| **30.** | **75** | *Aureobasidium pullulans* var. *pullulans* | Y-27056 | - | + | + | - | + | + | - | + | - | - | + | - | + | + | + | ++ | - | + | + | 6 | 95 | ++ | +++ | 119 | + | ++ | + | + | 200 | 45 | 116 | 40 | 100 | 50 | 88 |
| **31.** | **68** | *Debaryomyces robertsiae* | Y-6670 | - | - | - | - | - | + | - | - | - | - | + | - | - | ++ | - | - | - | - | - | 2 | 45 | ++ | +++ | 126 | ++ | - | - | - | 125 | 0 | 63 | 20 | 50 | 0 | 44 |
| **32.** | **64** | *Pichia membranifaciens* | Y-2026 | + | + | - | - | - | - | - | + | + | - | + | + | + | ++ | - | - | - | - | - | 6 | 69 | + | +++ | 101 | ++ | - | - | - | 125 | 20 | 79 | 40 | 80 | 100 | 69 |
| **33.** | **61** | *Barnettozyma californica* | Y-1680 | + | - | - | - | - | + | - | - | - | - | + | - | + | + | - | + | - | ++ | + | 4 | 74 | +++ | +++ | 126 | - | + | ++ | + | 175 | 5 | 95 | 40 | 90 | 50 | 69 |
| **34.** | **61** | *Fusarium oxysporum* | Y-1871 | - | - | - | - | - | - | - | + | + | - | - | - | ++ | - | - | - | - | - | - | 3 | 33 | +++ | +++ | 139 | - | - | - | - | 0 | 0 | 37 | 0 | 50 | 50 | 44 |
| **35.** | **61** | *Rhodotorula toruloides* | Y-6987 | - | - | - | - | - | - | - | + | + | + | + | + | ++ | + | - | - | - | - | + | 6 | 60 | + | +++ | 103 | + | - | - | - | 25 | 0 | 68 | 40 | 70 | 50 | 69 |
| **36.** | **61** | *Kwoniella mangroviensis* | Y-48353 | - | - | - | - | - | + | - | - | + | - | + | - | + | - | - | + | - | +++ | + | 4 | 102 | - | +++ | 104 | - | + | +++ | - | 275 | 0 | 142 | 20 | 120 | 0 | 94 |
| **37.** | **57** | *Yarrowia lipolytica* | Y-9635 | + | + | + | - | - | + | + | + | - | + | + | - | + | + | - | - | - | - | + | 7 | 55 | ++ | +++ | 125 | + | - | - | - | 25 | 50 | 47 | 60 | 40 | 100 | 50 |
| **38.** | **54** | *Candida viswanathii* | Y-6660 | + | - | - | - | + | - | - | - | + | - | + | - | + | + | - | - | + | - | + | 6 | 40 | +++ | +++ | 81 | + | - | - | - | 25 | 5 | 42 | 40 | 40 | 50 | 44 |
| **39.** | **54** | *Debaryomyces nepalensis* | Y-7534 | - | - | - | - | - | - | - | + | - | + | - | + | + | - | ++ | - | - | - | - | 5 | 43 | +++ | +++ | 133 | - | - | - | - | 0 | 0 | 47 | 40 | 70 | 50 | 56 |
| **40.** | **54** | *Aureobasidium pullulans* | Y-12972 | - | - | - | - | + | - | - | + | - | - | - | - | + | + | + | + | + | + | + | 5 | 52 | + | +++ | 115 | + | + | + | + | 100 | 0 | 68 | 20 | 70 | 50 | 56 |
| **41.** | **54** | *Debaryomyces* species | YB-3674 | - | - | - | - | - | - | - | - | - | - | - | - | - | - | - | - | - | - | - | 0 | 0 | +++ | +++ | 139 | - | - | - | - | 0 | 0 | 0 | 0 | 0 | 0 | 0 |
| **42.** | **50** | *Rhodotorula toruloides* | Y-1091 | - | - | - | - | - | + | - | - | + | - | + | + | + | + | - | - | - | - | + | 5 | 38 | ++ | +++ | 102 | + | - | - | + | 50 | 0 | 47 | 40 | 40 | 0 | 44 |
| **43.** | **50** | *Debaryomyces hansenii* | Y-7426 | - | - | - | - | - | - | - | - | - | - | - | - | ++ | - | + | ++ | - | - | - | 2 | 64 | ++ | +++ | 106 | - | ++ | - | - | 125 | 0 | 84 | 0 | 110 | 0 | 69 |
| **44.** | **50** | *Rhodotorula mucilaginosa* | Y-27053 | - | - | - | - | - | - | - | - | - | - | - | - | + | - | - | - | - | - | - | 1 | 5 | ++ | +++ | 131 | - | - | - | - | 0 | 0 | 5 | 0 | 10 | 0 | 6 |
| **45.** | **43** | *Komagataella phaffii* | Y-11430 | - | - | - | - | - | - | - | - | - | - | - | - | + | - | - | + | - | ++ | - | 1 | 48 | ++ | +++ | 129 | - | + | ++ | - | 150 | 0 | 68 | 0 | 70 | 0 | 44 |
| **46.** | **43** | *Lipomyces tetrasporus* | Y-11562 | + | - | - | - | + | - | + | - | - | + | - | - | + | + | + | + | - | + | + | 6 | 55 | + | +++ | 77 | + | + | + | - | 75 | 5 | 63 | 60 | 70 | 50 | 56 |
| **47.** | **39** | *Metschnikowia krissii* | Y-5390 | - | - | - | - | - | - | - | + | - | - | + | - | - | - | - | - | - | - | + | 2 | 17 | ++ | +++ | 109 | - | - | - | + | 25 | 0 | 21 | 0 | 10 | 50 | 19 |
| **48.** | **39** | *Scheffersomyces stipitis* | Y-11545 | - | - | - | - | - | - | - | - | - | - | - | - | - | - | + | ++ | - | - | - | 1 | 40 | +++ | +++ | 140 | - | ++ | - | - | 125 | 0 | 58 | 0 | 60 | 0 | 38 |
| **49.** | **39** | *Kluyveromyces aestuarii* | Y-17687 | - | - | - | - | - | - | + | + | - | + | + | - | + | - | - | - | - | - | - | 5 | 24 | +++ | +++ | 103 | - | - | - | - | 0 | 0 | 26 | 20 | 20 | 50 | 31 |
| **50.** | **39** | *Sporobolomyces salmonicolor* | Y-12936 | - | - | - | - | - | - | - | - | - | - | - | - | +++ | - | - | - | - | - | - | 1 | 48 | - | - | 3 | - | - | - | - | 0 | 0 | 53 | 0 | 100 | 0 | 63 |
| **51.** | **36** | *Rhodosporidiobolus fluvialis* | Y-12922 | - | - | - | - | - | - | - | - | + | - | - | - | + | - | + | + | + | + | + | 4 | 40 | ++ | +++ | 115 | - | + | + | + | 75 | 0 | 53 | 0 | 60 | 0 | 44 |
| **52.** | **36** | *Cutaneotrichosporon curvatus* | YB-775 | - | - | - | - | + | - | - | - | - | + | + | - | + | - | - | - | - | - | + | 4 | 24 | ++ | +++ | 123 | - | - | - | - | 0 | 0 | 26 | 40 | 10 | 0 | 25 |
| **53.** | **36** | *Candida taylori* | Y-27213 | - | - | - | - | - | - | - | - | - | - | - | - | ++ | - | - | - | - | - | - | 1 | 24 | +++ | +++ | 142 | - | - | - | - | 0 | 0 | 26 | 0 | 50 | 0 | 31 |
| **54.** | **36** | *Lipomyces starkeyi* | Y-11557 | - | - | - | - | - | - | - | - | - | - | - | - | - | - | - | - | - | - | +++ | 0 | 71 | + | ++ | 49 | - | - | - | +++ | 250 | 0 | 105 | 0 | 100 | 0 | 63 |
| **55.** | **32** | *Rhodotorula diobovata* | Y-9072 | - | - | - | - | - | - | - | - | - | - | - | - | - | - | - | - | - | - | - | 0 | 0 | ++ | +++ | 123 | - | - | - | - | 0 | 0 | 0 | 0 | 0 | 0 | 0 |
| **56.** | **32** | *Cutaneotrichosporon curvatus* | Y-1511 | - | - | - | - | - | - | - | - | + | - | - | - | - | + | + | + | + | + | + | 3 | 43 | ++ | +++ | 120 | + | + | + | + | 100 | 0 | 58 | 0 | 60 | 0 | 44 |
| **57.** | **32** | *Cyberlindnera xylosilytica* | Y-63739 | - | - | - | - | - | - | - | - | - | - | - | - | ++ | - | - | - | - | - | - | 1 | 24 | + | +++ | 111 | - | - | - | - | 0 | 0 | 26 | 0 | 50 | 0 | 31 |
| **58.** | **32** | *Cyberlindnera jadinii* | Y-17140 | - | - | - | - | - | - | - | - | - | - | + | - | + | - | + | - | - | - | + | 3 | 21 | +++ | +++ | 123 | - | - | - | + | 25 | 0 | 26 | 0 | 30 | 0 | 25 |
| **59.** | **32** | *Rhodotorula toruloides* | Y-1588 | + | - | - | - | - | - | - | - | - | - | - | - | - | + | + | + | - | - | - | 2 | 24 | + | +++ | 101 | + | + | - | - | 50 | 5 | 26 | 20 | 40 | 50 | 25 |
| **60.** | **29** | *Debaryomyces fabryi* | Y-17914 | - | + | - | - | - | - | + | + | - | - | + | - | + | - | + | - | - | - | + | 5 | 36 | +++ | +++ | 143 | - | - | - | + | 25 | 15 | 37 | 0 | 40 | 50 | 38 |
| **61.** | **29** | *Cystobasidium pallidum* | Y-9051 | - | - | - | - | - | + | - | - | + | - | + | + | + | + | - | - | - | - | + | 5 | 38 | + | +++ | 119 | + | - | - | + | 50 | 0 | 47 | 40 | 40 | 0 | 44 |
| **62.** | **29** | *Sporobolomyces salmonicolor* | Y-12936 | - | - | - | - | - | - | - | - | - | - | - | - | + | - | + | - | - | - | + | 2 | 24 | ++ | +++ | 115 | - | - | - | - | 50 | 0 | 32 | 0 | 40 | 0 | 25 |
| **63.** | **29** | *Saccharomyces cerevisiae* | CEN.PK2 | + | - | - | - | - | - | - | - | - | - | - | - | - | + | + | + | - | + | + | 2 | 36 | ++ | +++ | 67 | + | - | + | + | 75 | 5 | 42 | 20 | 50 | 50 | 31 |
| **64.** | **25** | *Lachancea thermotolerans* | Y-82819 | - | + | - | + | + | - | - | - | - | + | - | - | + | - | - | - | - | - | - | 3 | 24 | ++ | +++ | 102 | - | - | - | - | 0 | 65 | 16 | 40 | 10 | 0 | 19 |
| **65.** | **21** | *Barnettozyma salicaria* | Y-6780 | - | - | - | - | - | - | - | - | - | - | - | - | + | - | - | - | - | - | + | 1 | 10 | ++ | +++ | 114 | - | - | - | - | 0 | 0 | 11 | 0 | 10 | 0 | 6 |
| **66.** | **21** | *Cyberlindnera rhodanensis* | Y-11535 | - | - | - | - | - | - | - | - | - | - | - | - | + | + | - | + | - | + | - | 1 | 26 | ++ | +++ | 89 | + | + | + | - | 75 | 0 | 37 | 0 | 40 | 0 | 25 |
| **67.** | **18** | *Debaryomyces* species | YB-3673 | - | - | - | - | - | - | - | - | - | - | - | - | - | - | - | - | - | - | - | 0 | 0 | +++ | +++ | 145 | - | - | - | - | 0 | 0 | 0 | 0 | 0 | 0 | 0 |
| **68.** | **11** | *Kazachstania yasuniensis* | Y-63766 | - | - | - | - | - | - | - | - | + | - | - | - | - | - | - | + | - | + | - | 1 | 19 | - | +++ | 64 | - | + | + | - | 50 | 0 | 26 | 0 | 20 | 0 | 19 |
| **69.** | **11** | *Cyberlindnera fabianii* | Y-2167 | + | - | - | - | - | - | - | - | - | - | - | - | - | - | - | - | - | + | - | 1 | 12 | - | +++ | 124 | - | - | + | - | 25 | 5 | 11 | 20 | 20 | 50 | 13 |
| **70.** | **7** | *Cyberlindnera jadinii* | Y-7586 | - | - | - | - | + | - | - | - | - | - | - | - | - | - | - | - | - | - | - | 1 | 5 | - | +++ | 104 | - | - | - | - | 0 | 0 | 5 | 20 | 0 | 0 | 6 |
| **71.** | **7** | *Naumovozyma castellii* | Y-48898 | - | - | - | - | - | - | - | - | - | - | - | - | - | + | - | - | - | + | - | 0 | 14 | +++ | +++ | 70 | + | - | + | - | 50 | 0 | 21 | 0 | 20 | 0 | 13 |
| **72.** | **4** | *Candidozyma haemuli* | Y-27926 | - | - | - | - | - | - | - | - | - | - | - | - | - | - | - | - | - | - | - | 0 | 0 | - | +++ | 78 | - | - | - | - | 0 | 0 | 0 | 0 | 0 | 0 | 0 |
| **73.** | **4** | *Naumovozyma castellii* | Y-12630 | - | - | - | - | - | - | - | - | - | - | - | - | - | - | - | - | - | - | + | 0 | 7 | ++ | ++ | 55 | - | - | - | + | 25 | 0 | 11 | 0 | 10 | 0 | 6 |
| **74.** | **4** | *Pichia terricola* | Y-7549 | - | - | - | - | - | - | - | - | - | - | - | - | - | - | - | - | - | - | + | 0 | 7 | - | +++ | 103 | - | - | - | + | 25 | 0 | 11 | 0 | 10 | 0 | 6 |
| **75.** | **0** | *Yarrowia lipolytica* | Y-147 | - | - | - | - | - | - | - | - | - | - | - | - | - | - | - | - | - | - | - | 0 | 0 | + | +++ | 109 | - | - | - | - | 0 | 0 | 0 | 0 | 0 | 0 | 0 |
| **76.** | **0** | *Debaryomyces castelli* | Y-7423 | - | - | - | - | - | - | - | - | - | - | - | - | - | - | - | - | - | - | - | 0 | 0 | - | - | 0 | - | - | - | - | 0 | 0 | 0 | 0 | 0 | 0 | 0 |
| **77.** | **0** | *Tetrapisispora phaffii* | Y-8282 | - | - | - | - | - | - | - | - | - | - | - | - | - | - | - | - | - | - | - | 0 | 0 | - | +++ | 81 | - | - | - | - | 0 | 0 | 0 | 0 | 0 | 0 | 0 |
| **78.** | **0** | *Ogataea polymorpha* | Y-177 | - | - | - | - | - | - | - | - | - | - | - | - | - | - | - | - | - | - | - | 0 | 0 | - | +++ | 114 | - | - | - | - | 0 | 0 | 0 | 0 | 0 | 0 | 0 |
| **79.** | **0** | *Filobasidium* species | Y-1741 | - | - | - | - | - | - | - | - | - | - | - | - | - | - | - | - | - | - | - | 0 | 0 | - | - | 0 | - | - | - | - | 0 | 0 | 0 | 0 | 0 | 0 | 0 |
| **80.** | **0** | *Sakaguchia dacryoidea* | Y-9905 | - | - | - | - | - | - | - | - | - | - | - | - | - | - | - | - | - | - | - | 0 | 0 | - | - | 0 | - | - | - | - | 0 | 0 | 0 | 0 | 0 | 0 | 0 |
| **81.** | **0** | *Vanderwaltozyma polyspora* | Y-8283 | - | - | - | - | - | - | - | - | - | - | - | - | - | - | - | - | - | - | - | 0 | 0 | - | - | 0 | - | - | - | - | 0 | 0 | 0 | 0 | 0 | 0 | 0 |
| **82.** | **0** | *Papiliotrema mangaliensis* | Y-48462 | - | - | - | - | - | - | - | - | - | - | - | - | - | - | - | - | - | - | - | 0 | 0 | + | +++ | 116 | - | - | - | - | 0 | 0 | 0 | 0 | 0 | 0 | 0 |

\* strain designations are NRRL numbers unless otherwise noted
† overall score and overall rank determined by considering growth in all non-rich media tested, including those not shown in this table; ISM-specific subscores only include those media shown in this table (see scoring details in methods)
^ salinity notation, *n*S denotes *n* equivalents of seawater salt concentration
\$ counts number of unique carbon sources a strain grew in
white/-, no growth; light blue/+, growth; dark blue/++, good growth; purple/+++, exceptional growth
abbreviations: Glu. = Glucose, Lam. = Laminarin, Alg. = Alginate, Fuc. = Fucoidan, morph. = morphology, var. = variant

### Growth and Fermentation Characterization

All rich media were based on YPD (YEP-based), and xylose (YPX) and cellobiose (YPC) rich media were made by replacing glucose with the appropriate carbon source. To increase salinity, 8× salt mix used to make ISM media described earlier was added to one equivalent (1S), two equivalents (2S), three equivalents (3S), and five equivalents (5S) of seawater salinity. Minimal media were based on ISM media already described, and higher salinities were made as with rich media, by adding more 8× salt stock. Strains were streaked from glycerol stocks onto YPD agar plates with added 1S salt mix; they were incubated for three to five days at 30°C. Colonies were inoculated into 3 mL of YPDS in 28.5 mL glass culture tubes (Kimble^®^). Tubes were incubated overnight at 30°C on a Versa-Roll drum roller at approximately 35 rpm. YPD rich media with additional salt were made by making the YPD base and adding 1 equivalent of ocean salinity (YPDS), 3 equivalents (YPD3S), or 5 equivalents (YPD5S). YPX with 1 equivalent of ocean salinity (YPXS) and with 3 equivalents (YPX3S) were made similarly, and so was YPC with 1 (YPCS) and 3 (YP3CS) equivalents. All components were dissolved in DI water, pH corrected to 7, and filter sterilized using 0.2 micron bottle top filters (Nalgene™). In-house synthetic minimal media (ISM) was made identically as for high-throughput screening and filtered with the 0.2 micron bottle top filters.

#### Growth Rate Measurement

Each well of 96-well plates were filled with 100 *µ*L of the appropriate media. Each well was inoculated with 1 *µ*L of the appropriate overnight. 96-well plates were sealed using clear duct tape (Duck). Continuous 600 nm absorbance readings were taken in a Tecan Infinite^®^ 200 Pro MPlex. Plates were incubated at 30°C and read every ten minutes; they were mixed for two minutes prior to each read: 60 seconds linear shaking with 1 mm amplitude followed by 60 seconds orbital shaking with 1 mm amplitude. Readings continued until strains with growth reached stationary phase or four days passed. Exponential phase cell growth was modeled using the Monod model; maximum growth rates were calculated by fitting linear data via non-linear least squares.

#### Small-scale Fermentation

Rich media was used to fill 50 mL conical tubes (CellTreat) with 10 mL of the appropriate media. Each tube was inoculated with 50 *µ*L of overnight cultures then closed tightly. Tubes were incubated at 30°C on an orbital shaker (Eppendorf New Brunswick Innova 2300). Every 24 hours, we collected 1 mL samples into 2 mL centrifuge tubes (CellTreat). Samples were centrifuged in a microcentrifuge at 21,000 ×g for 5 minutes (Thermo Fisher Scientific). We transferred 750 *µ*L of supernatant to fresh 2 mL centrifuge tubes which were then stored at -80°C. Prior to metabolite analysis, samples were thawed completely at room temperature and then immediately centrifuged (Eppendorf) at 4°C at 18,000 ×g for 30 minutes. 500 *µ*L of supernatant was transferred to glass vials (Agilent Technologies) and 5 µL of sample was injected onto an Aminex HPX-87H columnm (Bio-Rad) and eluted with 5 mM H_2_SO_4_ at 55°C using a flow rate of 0.6 mL/min. Metabolite concentrations were obtained using refractive index detector using standard curves. These analyses were performed using an Agilent 1260 Infinity High-Performance Liquid Chromatography (HPLC) system. Alginate fermentations were otherwise identical, except we used ISM minimal media, at 1S salinity, to enable better tracking of metabolite fluxes. All metabolites were quantified as earlier except for alginate, which, after 1 in 20 sample dilution with ddH_2_O, was measured with an UK-Phenyl column (Imtakt Corporation) according to a published method [53].

#### Statistical analysis

All p-values were derived from the two-tailed Welch’s t-test.

## Results

### High-throughput metabolic and halotolerance screening

From national yeast collections, we selected 82 yeast strains, either isolated from high-salinity environments or previously reported as high-salinity tolerant (see methods). We screened these strains for their halotolerance and carbon utilization capabilities using two types of media: 1) in-house seawater mimic (ISM) minimal media of defined composition and 2) commercial seawater media (CSM) which was either real seawater or commercially available simulated compositions. We also tested ISM at pH 7.0 and 8.0, finding the former to be greatly preferred by most strains (Supplementary Data). We determined the ability of each yeast to grow in these different compositions by incubating strains at 30°C in 96-well plates and measuring their OD_600_ after 80 hours. We categorized (see methods) these endpoints as growth (+), good growth (++), or exceptional growth (+++). We then assigned each strain an overall score, encompassing its performance in all ISM and CSM media, along with subscores specific to various categories (see methods).

To screen for halotolerance, we used ISM media (containing 2% glucose) with four different salt concentrations: one (1S), two (2S), three (3S), and five (5S) equivalents of seawater salinity. In ISM, strains that did not grow at milder 1S and 2S conditions also did not grow in 3S or 5S, indicating that ISM may not be nutritive enough, relative to the rich media tested, and that no strains are extreme halophiles. Most of the top 20 strains (by overall score) grew at 3S (Table 1), and two of these, *Blastobotrys adeninivorans* and *Wickerhamomyces subpelliculosus* (Y-1822), even grew at 5S. Thus, the yeasts in our library were halotolerant to varying degrees, showing our initial selection (Fig. 1b) from national collections was successful.

To assess the metabolic flexibility of strains, we varied the carbon source in ISM media (Table 1). Most top 20 strains grew in more than six different carbon sources; two strains, *B. adeninivorans* and *Vanrija humicola*, grew in all 12 tested carbon sources. For mono- and disaccharides, most grew in glucose followed by sucrose and lactose. Many species were identified to grow in fucose, fucoidan, and alginate despite few literature reports of assimilation of these by yeast. Additionally, we tested whether supplementation with readily assimilable glucose could prime and boost polysaccharide metabolism. In general, top strains grew better when algal-derived polysaccharides were added to the media than with glucose alone. To estimate the polysaccharide carbon source contributions to final biomass, we subtracted glucose OD_600_ from polysaccharide + glucose OD_600_ values, obtaining four additional growth benchmarks (labeled subtractions in Table 1). Focusing on the top 20 strains, *Wickerhamomyces.anomalus*, *W. subpelliculosus* (Y-1839), *Yarrowia keelungensis*, *D. hansenii* (Y-1426), and *Naganishia liquefaciens* showed exceptional growth (+++) in at least one polysaccharide when primed with glucose even after subtracting their growth on glucose alone. Of these, *W. subpelliculosus* and *Y. keelungensis* did not grow in media containing only polysaccharide, demonstrating the effectiveness of adding glucose as a co-substrate.

We used CSM media (Table 2), consisting of real and mimic seawater, to determine how strain growth changes depending on composition and if ISM was representative of seawater. CSM media was more diverse in composition than ISM, and we additionally varied glucose and nitrogen and phosphate (N & P) availability to determine whether CSM media compositions were sufficiently rich in these nutrients to support growth. When glucose was dropped from the media, no strains had good growth (++), likely because media only contained trace carbon or growth being entirely carryover from pre-culturing. For similar reasons, most strains were unable to grow when N & P were dropped from the media. Even when keeping these nutrients (2% glucose and N & P) in media, strain growth varied both with base medium composition and salinity. We increased salinity in CSM to different extents due to different insolubility of commercial mixes (see methods). Strains typically grew better in real Atlantic seawater (ASW) over mimic compositions, indicating a preference for the former. Focusing on the top 20 strains, many strains had good growth (++) in 1S and 2S ASW media, showing halotolerance in ISM was qualitativey translatable to ASW. Although some strains grew exceptionally well in artificial seawater (RSW) media, fewer strains grew in RSW compared to even ISM which has less added nutrients. More strains grew in Instant Ocean^®^, than in RSW but not as many as in ASW. Similarly, more strains grew in Classic Sea Salt Mix (CSS) than in RSW, but not as many as in Instant Ocean^®^. We can very roughly say that strains preferred ASW followed by Instant Ocean^®^ and CSS. Overall, these data indicate that real seawater, ASW, is generally better for yeast growth than seawater mimics and strains only require carbon, nitrogen, and phosphate supplementation for good growth.

**Table 2.** Commercial seawater mimics top 35 high-throughput screening results.

| **Overall** |  |  |  | **Atlantic Seawater** |  |  |  |  |  |  | **Artificial Seawater** |  |  |  |  | **Inst. Ocean** |  |  | **CSS** |  |  |  |  |  |
| **Rank<sup>†</sup>** | **Score<sup>†</sup>** | **Species/Strain\*** | Salinity (S)<sup>^</sup> | 1 | 1 | 1 | 2 | 2 | 2 | **ASW** | 1 | 2 | 3 | 5 | **RSW** | 1 | 1 | 1 | 1 | 1 | 2 | **Mimics** | **CSM Subscore** | **CSM Halotolerance** |
|  |  |  | N & P<sup>≠</sup> | ✓ |  | ✓ | ✓ |  | ✓ |  | ✓ | ✓ | ✓ | ✓ |  | ✓ |  | ✓ | ✓ | ✓ | ✓ |  |  |  |
|  |  |  | Glucose |  | ✓ | ✓ |  | ✓ | ✓ |  | ✓ | ✓ | ✓ | ✓ |  |  | ✓ | ✓ |  | ✓ | ✓ |  |  |  |
|---|---|---|---|---|---|---|---|---|---|---|---|---|---|---|---|---|---|---|---|---|---|---|---|---|
| **1.** | **300** | *Millerozyma farinosa* | Y-12695 | + | - | ++ | - | - | ++ | 183 | ++ | ++ | ++ | - | 375 | + | + | ++ | - | ++ | + | 260 | 244 | 310 |
| **2.** | **296** | *Blastobotrys adeninivorans* | Y-17692 | - | + | ++ | + | - | ++ | 200 | ++ | ++ | + | - | 275 | - | - | ++ | - | ++ | + | 160 | 213 | 230 |
| **3.** | **264** | *Wickerhamomyces anomalus* | Y-63165 | + | - | ++ | - | - | ++ | 183 | ++ | - | - | - | 125 | - | - | + | - | ++ | + | 65 | 144 | 140 |
| **4.** | **254** | *Blastobotrys raffinosifermentans* | Y-27150 | - | - | ++ | - | - | ++ | 167 | +++ | ++ | + | - | 400 | - | - | ++ | - | + | + | 165 | 206 | 235 |
| **5.** | **214** | *Lipomyces arxii* | Y-17921 | - | - | ++ | + | - | + | 117 | ++ | + | - | - | 150 | - | - | + | - | ++ | + | 75 | 125 | 110 |
| **6.** | **204** | *Wickerhamomyces subpelliculosus* | Y-67 | + | - | ++ | - | - | ++ | 183 | ++ | - | - | - | 125 | - | - | + | - | + | - | 35 | 113 | 110 |
| **7.** | **175** | *Wickerhamomyces subpelliculosus* | Y-1839 | + | - | ++ | - | - | ++ | 183 | ++ | + | - | - | 150 | - | - | + | - | + | + | 55 | 125 | 130 |
| **8.** | **168** | *Cyberlindnera saturnus* | Y-1304 | + | - | ++ | - | - | ++ | 183 | - | - | - | - | 0 | + | + | + | + | ++ | + | 40 | 131 | 115 |
| **9.** | **168** | *Vanrija humicola* | Y-12944 | - | - | + | + | - | + | 50 | - | - | - | - | 0 | + | - | + | + | ++ | ++ | 80 | 100 | 95 |
| **10.** | **154** | *Debaryomyces maramus* | Y-2171 | + | - | ++ | - | - | ++ | 183 | ++ | - | - | - | 125 | + | - | + | - | ++ | + | 65 | 150 | 140 |
| **11.** | **146** | *Bullera alba* | Y-8908 | + | - | ++ | - | - | ++ | 183 | - | - | - | - | 0 | - | - | + | - | + | - | 10 | 81 | 85 |
| **12.** | **139** | *Torulaspora delbrueckii* | Y-48913 | - | - | ++ | - | - | + | 100 | + | - | - | - | 25 | - | + | + | - | ++ | + | 45 | 94 | 80 |
| **13.** | **132** | *Yarrowia keelungensis* | Y-63742 | + | - | + | - | - | ++ | 117 | - | - | - | - | 0 | + | - | - | + | ++ | + | 35 | 94 | 90 |
| **14.** | **132** | *Debaryomyces udenii* | Y-17354 | + | - | ++ | + | - | ++ | 200 | + | - | - | - | 25 | - | - | + | - | + | - | 15 | 94 | 90 |
| **15.** | **125** | *Debaryomyces hansenii* | Y-1426 | - | + | + | - | - | + | 50 | - | + | - | - | 25 | - | - | + | - | + | + | 30 | 44 | 45 |
| **16.** | **118** | *Debaryomyces hansenii* | Y-10976 | - | - | + | - | - | + | 33 | - | + | - | - | 25 | + | - | - | + | + | - | 15 | 38 | 30 |
| **17.** | **118** | *Debaryomyces nepalensis* | Y-7108 | + | - | + | - | - | + | 50 | + | ++ | - | - | 150 | - | - | + | - | + | + | 75 | 75 | 90 |
| **18.** | **114** | *Debaryomyces* species | YB-3672 | - | - | + | - | - | + | 33 | - | - | - | - | 0 | - | - | + | + | + | - | 10 | 31 | 25 |
| **19.** | **114** | *Magnusiomyces paraingens* | Y-7930 | + | + | ++ | - | + | ++ | 217 | + | - | - | + | 50 | - | + | + | - | + | - | 55 | 113 | 120 |
| **20.** | **114** | *Debaryomyces hansenii* | Y-6666 | + | - | + | - | - | ++ | 117 | + | + | + | - | 75 | + | - | ++ | + | + | + | 80 | 119 | 130 |
| **21.** | **93** | *Candida sharkiensis* | Y-48380 | + | - | ++ | - | - | + | 117 | + | - | - | - | 25 | - | + | + | - | + | - | 15 | 69 | 50 |
| **22.** | **93** | *Cutaneotrichosporon oleaginosum* | ATCC 20509 | - | - | + | - | - | + | 33 | - | - | - | - | 0 | - | - | + | - | + | - | 10 | 25 | 25 |
| **23.** | **89** | *Debaryomyces hansenii* | Y-68 | - | - | + | - | - | + | 33 | - | - | - | - | 0 | - | - | - | - | - | - | 0 | 13 | 15 |
| **24.** | **89** | *Spathaspora passalidarum* | Y-27907 | - | - | ++ | - | - | + | 100 | - | - | - | - | 0 | - | - | + | - | - | - | 5 | 44 | 40 |
| **25.** | **86** | *Lipomyces starkeyi* | Y-1388 | - | - | - | - | - | - | 0 | - | - | - | - | 0 | - | - | - | - | - | - | 0 | 0 | 0 |
| **26.** | **86** | *Naganishia liquefaciens* | Y-27051 | - | - | - | - | - | - | 0 | - | - | - | - | 0 | - | - | + | - | - | - | 5 | 6 | 5 |
| **27.** | **82** | *Solicoccozyma fuscescens* | Y-17206 | - | - | + | - | - | ++ | 100 | - | - | - | - | 0 | - | - | + | - | - | - | 5 | 44 | 60 |
| **28.** | **79** | *Kluyveromyces marxianus* | Y-176 | - | - | + | - | - | + | 33 | - | - | - | - | 0 | - | - | + | - | + | - | 10 | 25 | 25 |
| **29.** | **79** | *Scheffersomyces stipitis* | Y-7124 | - | - | + | - | - | + | 33 | + | - | - | - | 25 | - | - | + | - | + | - | 15 | 31 | 30 |
| **30.** | **75** | *Aureobasidium pullulans* var. *pullulans* | Y-27056 | - | - | + | - | - | + | 33 | + | - | - | - | 25 | - | + | + | - | + | - | 15 | 38 | 30 |
| **31.** | **68** | *Debaryomyces robertsiae* | Y-6670 | + | - | + | - | - | ++ | 117 | - | - | - | - | 0 | + | - | ++ | - | + | - | 30 | 88 | 85 |
| **32.** | **64** | *Pichia membranifaciens* | Y-2026 | - | - | - | + | - | ++ | 100 | + | - | - | - | 25 | - | - | - | - | - | - | 5 | 44 | 55 |
| **33.** | **61** | *Barnettozyma californica* | Y-1680 | + | + | + | - | - | + | 67 | + | - | - | - | 25 | + | - | + | + | + | - | 15 | 56 | 30 |
| **34.** | **61** | *Fusarium oxysporum* | Y-1871 | + | + | ++ | - | + | + | 150 | + | - | - | - | 25 | + | - | + | + | + | + | 25 | 94 | 60 |
| **35.** | **61** | *Rhodotorula toruloides* | Y-6987 | + | + | + | - | - | - | 50 | + | - | - | - | 25 | + | + | + | - | + | + | 25 | 56 | 30 |

\* strain designations are NRRL numbers unless otherwise noted
† overall score and overall rank determined by considering growth in all non-rich media tested, including those not shown in this table; the subscores only include those media shown in this table (see scoring details in methods)
^ salinity notation, *n*S denotes *n* equivalents of seawater salt concentration
\$ counts number of unique carbon sources a strain grew in
white/-, no growth; light blue/+, growth; dark blue/++, good growth; purple/+++, exceptional growth
abbreviations: Glu. = Glucose, Lam. = Laminarin, Alg. = Alginate, Fuc. = Fucoidan, morph. = morphology, var. = variant
top 35 strains shown for brevity, remaining results can be found in Supplementary Table S1

The top strains in our screen had robust growth across many conditions, as opposed to growing very well in just a few, and had high ISM and CSM subscores. More specifically, all top 20 strains had good growth (++) in multiple ISM or CSM media and ten grew exceptionally well (+++) in at least one medium (excluding rich media). Of these top 20 strains, 16 grew exceptionally well in both rich media Marine Broth Dextrose (MBD) and Yeast extract Peptone Dextrose (YPD) used as positive controls; the rest were good growers in MBD and exceptional (+++) in YPD (Table 1). Many species have common taxonomic genre and some were consistently highly ranked. For example, of eight *Debaryomyces* species, five appeared in the top 20 strains. Thus, top strains identified from our screens were broadly halotolerant and metabolically diverse.

We selected nine strains for further phenotypic characterization based on screening performance. *Millerozyma farinosa*, *B. adeninivorans*, and *W. anomalus* were selected as the top three strains by overall rank. Based on ISM subscore, *W. anomalus*, was higher than *B. adeninivorans* and was in the top 3 of every subscore category shown in Table 1 except land biomass. As well-studied control strains, we included *S. cerevisiae* and *S. stipitis* (Y-11545) for glucose and xylose fermentation respectively and *D. hansenii* (Y-7426) for halotolerance. Some strains in our screen have not been taxonomically identified at the species level, and thus we picked two *Debaryomyces* species, YB-3673 (*Debaryomyces species* 1) and YB-3672 (*Debaryomyces species* 2), for characterization and comparison to known *D. hansenii* (Y-7426). Lastly, to estimate the stringency our initial screen, we also selected *C. taylori* as a relatively poor performing strain still able to grow well in rich media. All of these nine strains were subjected to more in-depth phenotypic evaluation.

### Strain growth at increasing salinity

We quantified the ability of selected yeasts to grow in high-salinity media by measuring their growth kinetics. We initially used rich media to obtain upper bounds for growth rates. In YPD (Fig. 2a) with no added salt, *S. cerevisiae* had the fastest growth rate of 0.60 h^−1^. The next fastest growing strains, *Debaryomyces* sp. 1, *C. taylori*, and *B. adeninivorans* grew approximately 75% as fast as *S. cerevisiae*. When adding 1S salt concentration to YPD (YPDS), *S. stipitis*, *Debaryomyces* sp. 2, *C. taylori*, *B. adeninivorans*, and *W. anomalus* maintained similar growth rates while *S. cerevisiae* grew slower. Although increasing salt concentration to 3S (YPD3S) further decreased many growth rates, all strains other than *S. cerevisiae* still had measurable growth rates. Because YPD enables most yeast species to grow exceptionally well (Fig. 1), we additionally measured growth kinetics in ISM media (minimal media) to better discriminate between strains. In ISM media with glucose as carbon source, overall growth rates were slower than in rich media (Fig. 2b), reflecting the lower nutrient availability. For example, *S. cerevisiae* had a growth rate 80% lower in ISM medium with no added salt (ISMD) than in YPD. Overall growth trends in ISM media were similar to YPD, but increasing salinity of ISM media resulted in more severe growth inhibition. Of all strains, *Debaryomyces* sp. 1 grew fastest in ISMD as well as in ISM with 1S salinity (ISMDS), showing it is robust in limited nutrient environments.

**Fig. 2.**
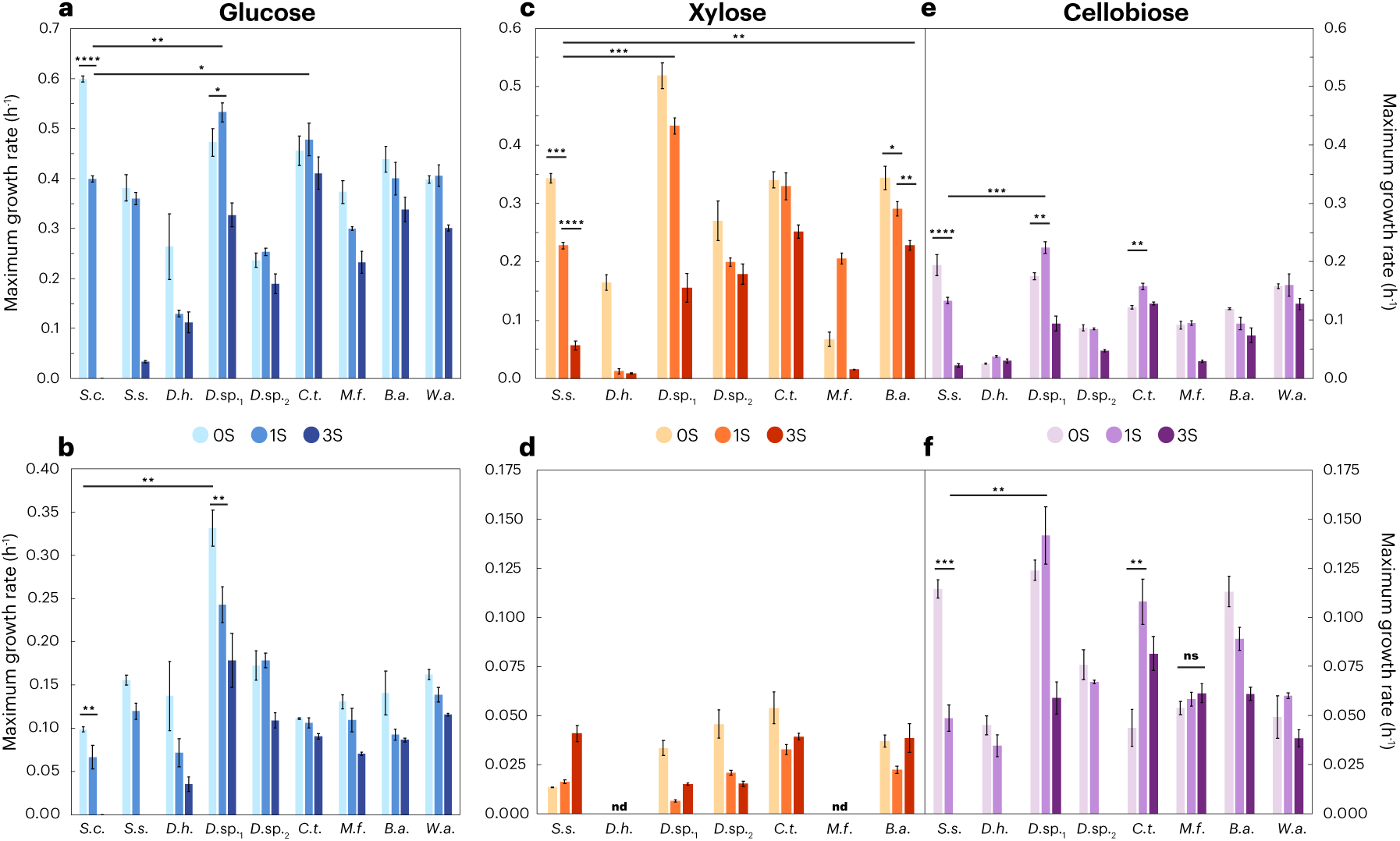
Maximum growth rates of selected yeast species in rich and minimal media with various carbon sources and 0, 1, or 3S salinities. Strains unable to grow on xylose or cellobiose were not measured. (a) Rich YEP media with glucose. (b) ISM minimal media with glucose. (c) Rich YEP media with xylose. (d) ISM minimal media with xylose. (e) Rich YEP media with cellobiose. (f) ISM minimal media with cellobiose. Xylose and cellobiose graphs are combined to emphasize they use same growth rate scales. All data are mean values of three replicates; error bars represent standard deviation of three replicates. * *p<* 0.05, ** *p<* 0.01, *** *p<* 0.001, **** *p<* 0.0001.

To evaluate how well the selected yeasts grow using carbon sources found in lignocellulosic feedstocks, we measured growth rates in media containing either xylose or cellobiose as carbon source. *S. cerevisiae* was excluded from these analyses because it cannot naturally metabolize these sugars; *W. anomalus* was excluded from xylose experiments for the same reason. In xylose rich media (Fig. 2c) without added salt (YPX), *Debaryomyces* sp. 1 grew fastest at 0.52 h*^—^*^1^, slightly faster than in YPD. In contrast, *S. stipitis*, grew just as well in YPX as in YPD. All other strains grew faster in YPD than YPX, and increasing salinity to 1S (YPXS) generally decreased growth rates, except for *C. taylori*. Xylose seemed to reduce halotolerance as more strains were unable to maintain their growth rates with increasing salinity in YPX than in YPD. Similar to YPD, increasing concentration to 3S (YPX3S) decreased growth rates even further in most strains except *Debaryomyces* sp. 2. Specifically, *C. taylori* and *B. adeninivorans* grew as fast as *S. stipitis* in YPX and faster than it at higher salinities; *Debaryomyces* sp. 1 grew faster than *S. stipitis* at all salinities. In minimal media containing xylose (Fig. 2d) with no added salt (ISMX), all strains grew slower overall than in YPX. Here, increasing salinity changed growth rates of most strains, but differences were generally small as absolute growth rates were already low. In cellobiose rich media (Fig. 2e) with no added salt (YPC), strains again grew slower than in YPD. *Debaryomyces* sp. 1 and *S. stipitis* grew fastest, but were at least 50% slower than in YPD. Most strains maintained their growth rates when increasing salinity to 1S (YPCS). As with ISMD and ISMX, in cellobiose minimal media (Fig. 2f) with no added salt (ISMC), strains grew slower than in YPC. The overall fastest growing strain in ISMC with 1S salinity (ISMCS) was *Debaryomyces* sp. 1. Generally, we found that our selected strains metabolize lignocellulosic sugars despite the increasing salinity.

### Fermentation and chemical production at increasing salinity

We characterized the high-salinity bioproduction potential of selected strains in 10 mL fermentations with increasing salt concentrations and glucose as carbon source, measuring ethanol titers and yields at multiple time points. We used the same salinities from growth kinetic experiments (Fig. 2) and also tested 5S, expecting strains to grow better in larger volumes with improved aeration. After 48 hours, most strains had ethanol titers (Fig. 3a) similar to *S. cerevisiae* of nearly 8.0 g L^−1^ in YPD with no added salt. *S. stipitis*, *M. farinosa*, *B. adeninivorans*, and *W. anomalus* ethanol yields were also comparable to *S. cerevisiae* at 0.4 g of ethanol per g of glucose consumed (Fig. 3b). When increasing salt concentration to 1S, most strains maintained their ethanol titers and yields. However, increasing concentration to 3S generally decreased ethanol production except for *Debaryomyces* sp. 1, *M. farinosa*, and *C. taylori*. These strains also had titers and yields in YPD3S far greater than *S. cerevisiae* and comparable to its performance in YPDS. At 5S salt concentration (YPD5S), *Debaryomyces* sp. 1, *C. taylori*, *B. adeninivorans*, and *W. anomalus* still produced ethanol; *Debaryomyces* sp. 1 and *W. anomalus* actually maintained ethanol titers and yields compared to in YPD3S. Despite the extreme 5S conditions, *W. anomalus* had titers and yields similar to *S. cerevisiae* in YPDS. Although *M. farinosa* achieved high yields in YPD5S, with low ethanol titers, this is consistent with minimal growth and glucose consumption observed with the strain.

**Fig. 3.**
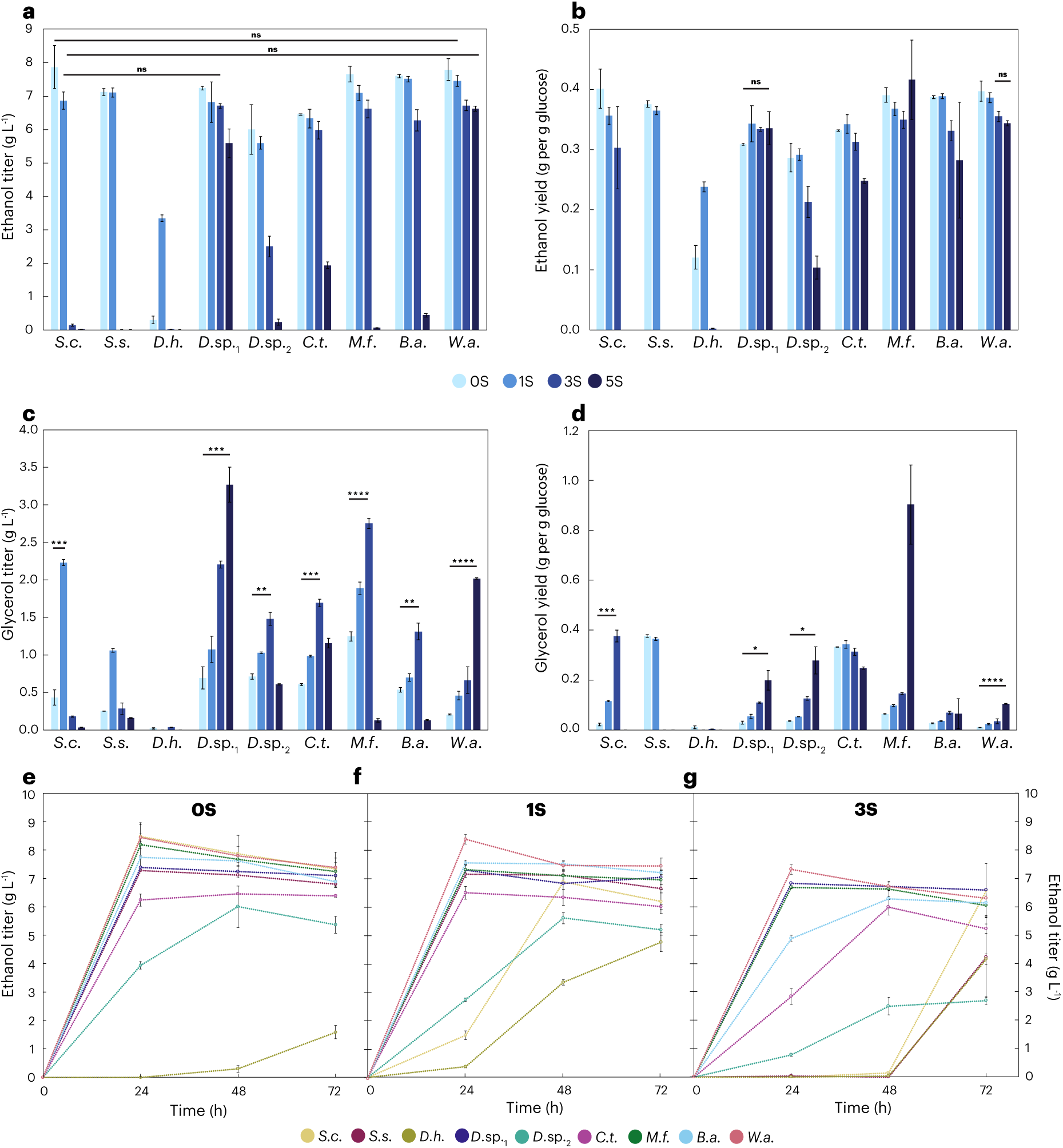
Ethanol and glycerol production of selected strains at increasing salt concentration in YEP rich media with glucose as carbon source (YPD). Single timepoints for titer and yields are after 48 hours of fermentation. Ethanol titer timecourse shows titers at 24, 48, and 72 hours. (a) Ethanol titers. (b) Ethanol yields. (c) Glycerol titers. (d) Glycerol yields. (e) Ethanol titers throughout fermentation in YPD media. (f) Ethanol titers throughout fermentation in YPD media with 1S added salt concentration. (g) Ethanol titers throughout fermentation in YPD media with 3S added salt concentration. All data are shown as mean values of three replicates; error bars represent standard deviation of three replicates. * *p<* 0.05, ** *p<* 0.01, *** *p<* 0.001, **** *p<* 0.0001.

We additionally measured glycerol and acetate production to assess competing metabolic fluxes away from ethanol. In YPD with no added salt, *S. cerevisiae* produced approximately 0.50 g L*^—^*^1^ of glycerol with low yields (Fig. 3c and d). Most other strains showed low to moderate glycerol production, with *M. farinosa* producing the highest titers of ∼1.4 g L^−1^. Increasing salt concentration to 1S increased glycerol titers and yields of most strains, indicating glycerol production may be a mechanism to confer halotolerance. In YPDS, *S. cerevisiae* experienced the highest increase in glycerol production. Increasing salt concentration to 3S further increased glycerol yields in most strain that grew, except *S. stipitis* and *C. taylori*. In the case of *S. stipitis*, it is likely that cell impairment is responsible. However, for *C. taylori*, maintaining the same yields was sufficient to increase glycerol titers at increasing salinities, and alternative mechanisms of helotolerance may also be playing a role. Consistent with a general protective effect of glycerol, the highest overall glycerol titers and yields were observed in YPD5S by *Debaryomyces* sp. 1 and *W. anomalus*. As for acetate production with increasing salinity, the trends are less clear, and some strains increased or decreased production while others stayed the same (Supplementary Fig. S2). Strains whose ethanol yields decreased with increasing salinity, *Debaryomyces* sp. 2, *B. adeninivorans*, and *W. anomalus* (Fig. 3b), mostly had increased glycerol and acetate yields, indicating that these metabolites may compete with ethanol production. To see if production of these metabolites changed peak ethanol production, we assessed ethanol titers at multiple time points. Most strains achieved their maximum ethanol titers within 24 hours in YPD and YPDS (Figs. 3e and f). In YPD3S (Fig. 3g), only *Debaryomyces* sp. 1, *M. farinosa*, and *W. anomalus* did, indicating possible metabolic burdens caused by increased salinity for other strains. Altogether, decreased ethanol production at high salinity may be caused, at least in part, by the cell’s response to increase production of other metabolites, which are potentially associated to halotolerance mechanisms.

We similarly assessed ethanol production in high-salinity using xylose as carbon source. Of the selected strains, we only tested those that grew in both rich and ISM minimal media in growth kinetic experiments (Fig. 2). After 48 hours of fermentation in YPX (no added salt), *S. stipitis*, was the only strain to show substantial ethanol production, reaching 8.0 g L*^—^*^1^ with yields of approximately 0.4 g per g of xylose (Figs. 4a and b); other strains, except *B. adeninivorans*, produced less than 1 g/L. When increasing salt concentration to 1S, *S. stipitis* titers and yields decreased significantly. In contrast, *B. adeninivorans* titers were unchanged and yield actually increased slightly. Further increasing salinity to 3S drastically inhibited ethanol production by *S. stipitis*, and *B. adeninivorans* became the highest producer. The unusually high *Debaryomyces* sp. 2 yield at 3S salinity is a consequence of the very low growth of this strain as previously discussed. We measured glycerol production (Supplementary Fig. S3) which showed similar trends as glucose fermentations. We also measured production of the sugar alcohol xylitol, used in the food industry as a low calorie sweetener [54], which is commonly observed in xylose fermentation. We observed that most strains produced over 1.0 g L*^—^*^1^ of xylitol in YPX, with *B. adeninivorans* producing 6.5 g L*^—^*^1^ (Fig. 4c). Similar to ethanol production, increasing salinity decreased xylitol titers, but in this case, all yields (Fig. 4d) fell as well. Interestingly, *Debaryomyces* sp. 1, *C. taylori*, and *B. adeninivorans*, all of which had low ethanol titers (Figs. 4a), produced two to three-fold more xylitol than ethanol. In contrast, *S. stipitis*, which produced the most ethanol, produced very little xylitol. Because xylitol is an intermediate metabolite in xylose fermentation, these results imply a metabolic bottleneck in xylose to ethanol conversion. As with glucose fermentation, we sampled multiple time points to assess strain performance throughout fermentation. Unlike fermentation in YPD media, all strains required more than 24 hours to reach maximum ethanol production in YPX and even longer in YPXS (Figs. 4e and f). We also tested xylose fermentations in minimal media (Supplementary Fig. S4), and as expected, strains grew much better in the rich media and trends were generally the same. All of the fermentation data indicate xylose metabolism is less efficient than glucose, and increasing salinity impacts strains differently.

**Fig. 4.**
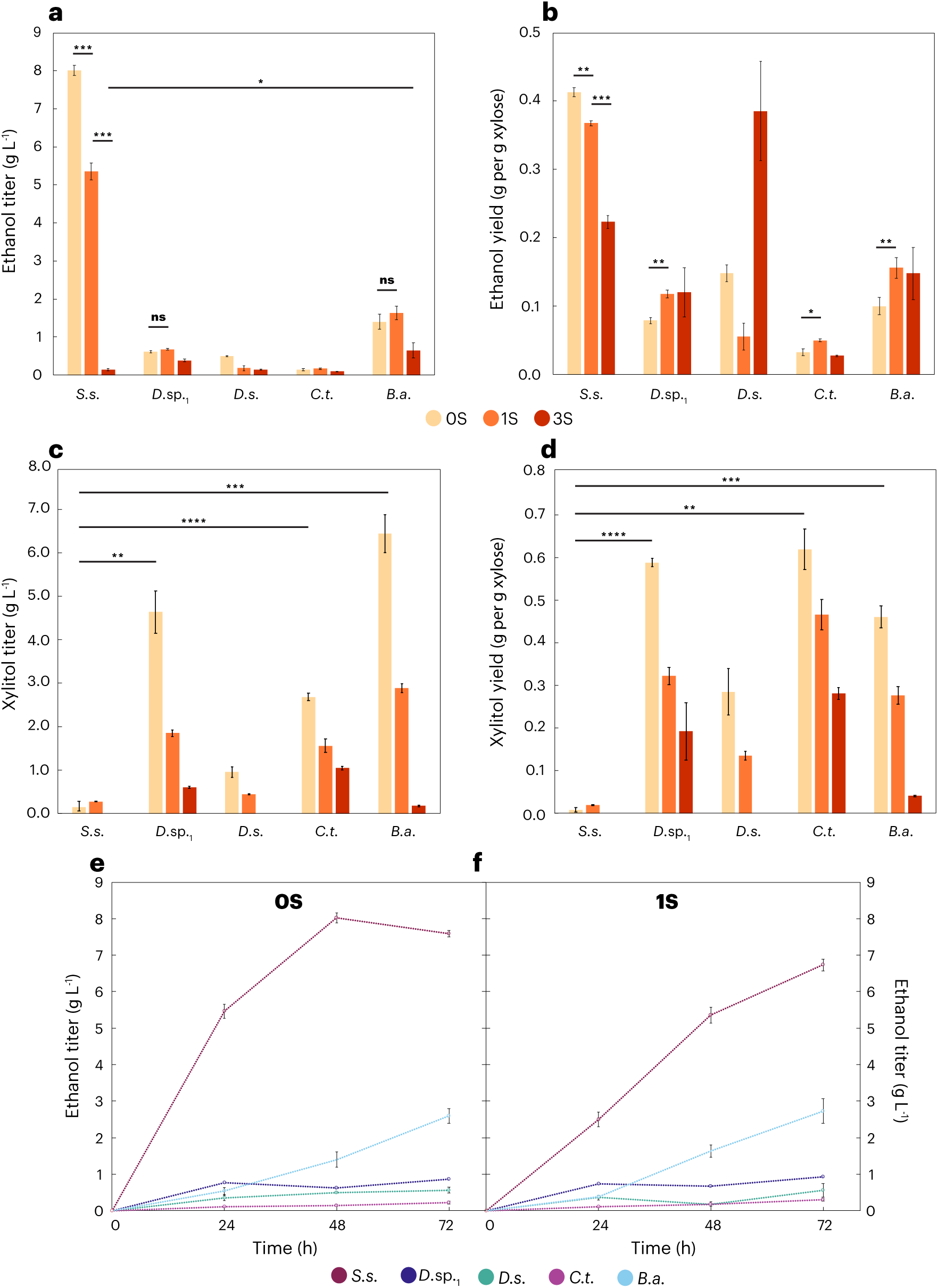
Ethanol and xylitol production of selected strains at increasing salt concentration in YEP rich media with xylose as carbon source (YPX). Single timepoints for titers and yields are after 48 hours of fermentation. Ethanol titer timecourse shows titers at 24, 48, and 72 hours. (a) Ethanol titers. (b) Ethanol yields. (c) Xylitol titers. (d) Xylitol yields. (e) Ethanol titers throughout fermentation in YPX media. (f) Ethanol titers throughout fermentation in YPX media with 1S added salt concentration. All data are shown as mean values of three replicates; error bars represent standard deviation of three replicates. * *p<* 0.05, ** *p<* 0.01, *** *p<* 0.001, **** *p<* 0.0001.

For most strains, cellobiose fermentations gave similar trends, although there were generally higher ethanol titers than in xylose but less than in glucose (Figs. 5a and b). Increasing salinity seemed to increase ethanol titers and yields for *Debaryomyces* sp. 1 and *M. farinosa*, suggesting slight advantages for higher salt concentrations in this carbon source. This observed preference is not entirely consistent for *M. farinosa* which did not grow significantly faster in cellobiose with higher salinity (Fig. 2). However, for *Debaryomyces* species 1, it both grew faster and had higher ethanol yields in YPCS than in YPC. Looking at ethanol concentrations over multiple time points, no strain reached maximum ethanol titers in YPC within 48 hours (Fig. 5c), indicating cellobiose catabolism may be metabolically more costly than glucose or xylose. When increasing salinity to 1S (Fig. 5d), *M. farinosa* ethanol production trend over time was unchanged. However, *Debaryomyces* sp. 1 performed much better in 1S than 0S, even surpassing *M. farinosa* ethanol titers after 72 hours. As with xylose, trends in minimal media cellobiose fermentations (Supplementary Fig. S5) were similar to in rich media. These results indicate that halotolerance is not independent of media composition, and thus some strains have advantages for high-salinity lignocellulosic bioprocessing over others.

**Fig. 5.**
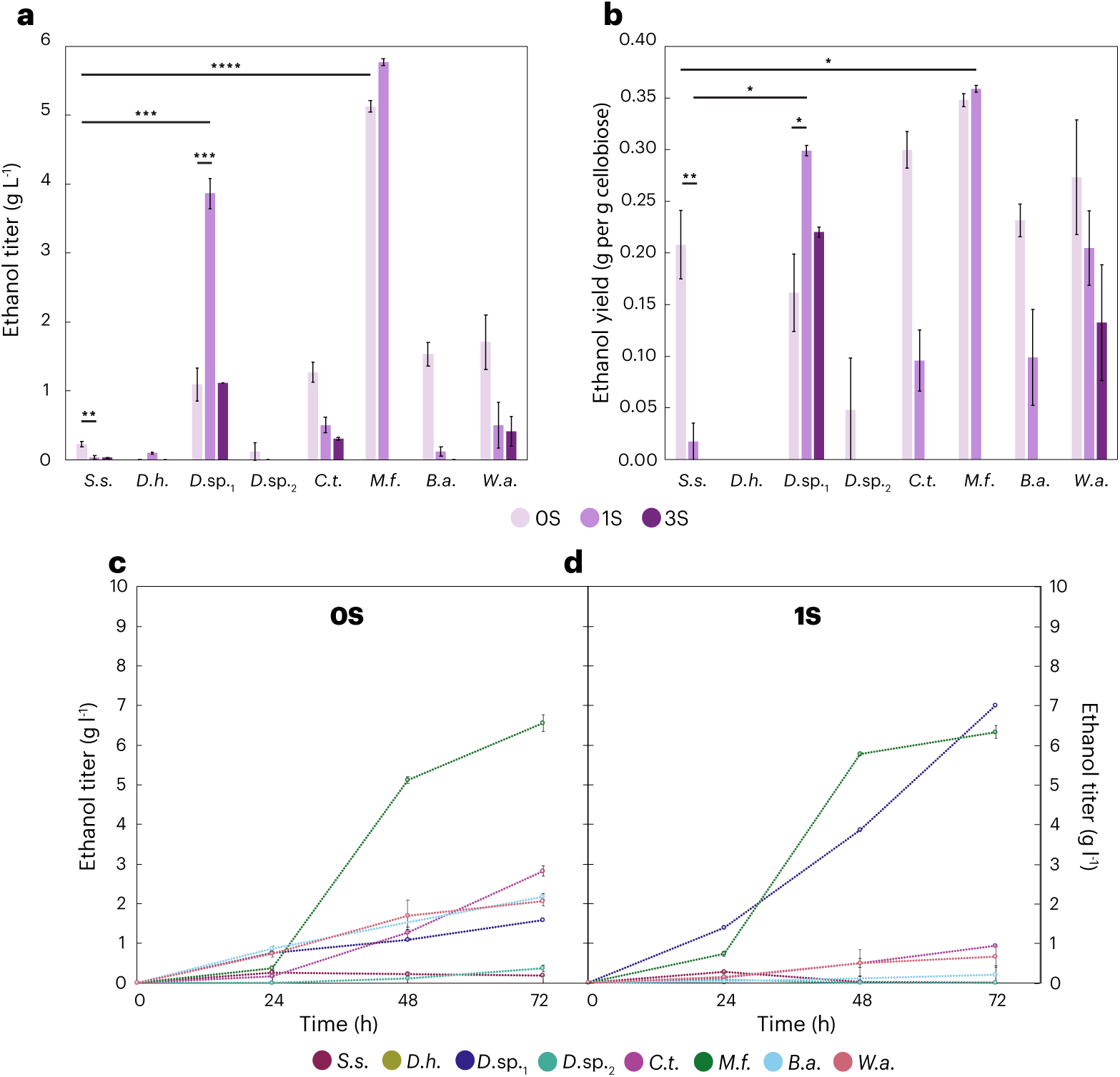
Ethanol production of selected strains at increasing salt concentration in YEP rich media with cellobiose as carbon source (YPC). Single timepoints for titers and yields are after 48 hours of fermentation. Ethanol titer timecourse shows titers at 24, 48, and 72 hours. (a) Ethanol titers. (b) Ethanol yields. (c) Ethanol titers throughout fermentation in YPC media. (d) Ethanol titers throughout fermentation in YPX media with 1S added salt concentration. All data are shown as mean values of three replicates; error bars represent standard deviation of three replicates. * *p <* 0.05, ** *p<* 0.01, *** *p<* 0.001, **** *p<* 0.0001.

### Investigating alginate as a fermentable algal carbon source

We were interested in the potential application of these selected strains to convert polysaccharides from brown macroalgae into other chemicals, we determined their ability to assimilate alginate. The original screening results (Fig. 1) showed that some strains grew exceptionally (+++) when adding glucose to alginate media. Therefore to enhance growth, we again added glucose to alginate ISM minimal media and performed fermentations at 1S salinity. After 24 hours, we measured glucose, alginate, ethanol, and glycerol concentrations. We calculated product yields based solely on glucose consumption, assuming no contribution of alginate to product formation, to facilitate direct comparisons between strains and with media containing glucose as sole carbon source. Adding alginate to ISMDS media increased ethanol yields in *C. taylori*, *B. adeninivorans*, and *W. anomalus* (Fig. 6a) compared to media with glucose alone. We also found increased glycerol production in the first two of these strains along with *Debaryomyces* sp. 1 (Fig. 6b). We found that in all fermentations, excluding those with *S. cerevisiae*, alginate concentrations decreased (Fig. 6c) irrespective of whether glucose had been completely assimilated (Fig. 6d). In contrast, *S. cerevisiae* ethanol and glycerol yields were the same with or without alginate, consistent with its inability to assimilate alginate [55]. In conclusion, most strains show evidence of alginate consumption with enhanced production of ethanol, glycerol, or both, highlighting their potential use in the assimilation and conversion of this seaweed polysaccharide.

**Fig. 6.**
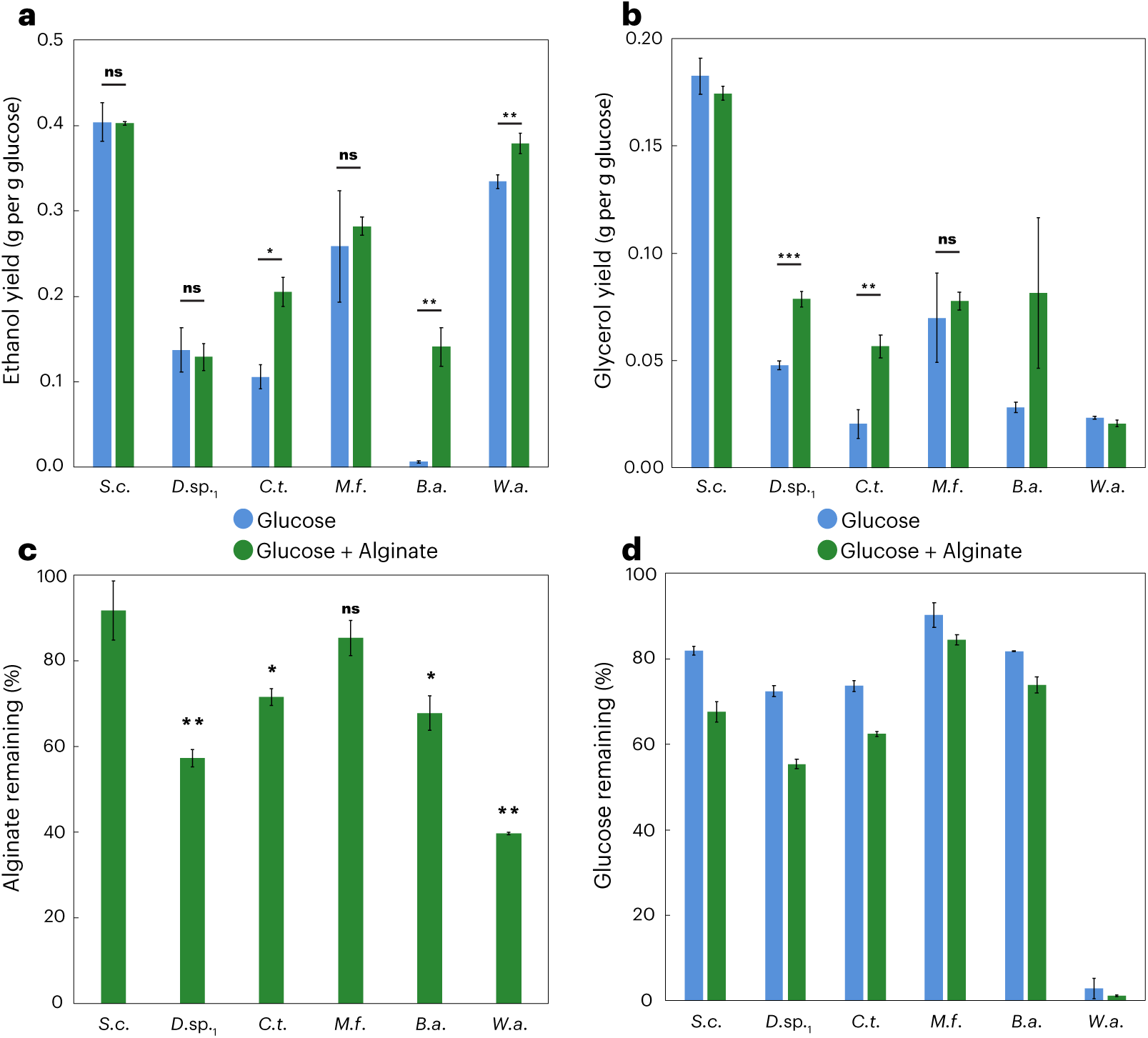
Metabolite concentrations and yields after 24 hour fermentation in ISM minimal media with glucose as sole carbon source or with glucose and alginate. (a) Comparison of ethanol yields in glucose versus glucose and alginate media assuming ethanol flux is entirely from glucose. (b) Comparison of glycerol yields in glucose versus glucose and alginate media assuming glycerol flux is entirely from glucose. (c) Percent alginate remaining at the end of fermentation in media containing alginate. For all strains, statistical significance is calculated relative to *S. cerevisiae*. (d) Percent glucose remaining at the end of fermentation. All data are shown as mean values of three replicates; error bars represent standard deviation of three replicates. * *p<* 0.05, ** *p<* 0.01, *** *p<* 0.001, **** *p<* 0.0001.

## Discussion

### High-throughput screens in realistic conditions identified important phenotypes

This work characterizes phenotypes of 82 underexplored, non-conventional yeast strains for high-salinity fermentation applications. Our high-throughput, semi-quantitative screening strategy enabled a broad combinatorial evaluation of all strains in various salinities, seawater compositions, pHs, and substrates. Recent screening studies use solid formats without systematically varying carbon source, limiting quantitative and phenotypic assessment [56, 57]. Most industrial bioprocesses are submerged fermentations [58], and strain halotolerance, among other characteristics, varies between solid and liquid [59]. Thus, we used liquid media and realistic seawater compositions. Low-ranked strains from screening performed better in scaled-up experiments albeit not better than top-ranked strains, indicating our screens were stringent but still enabled relative assessments. This was not the case for all strains, and some were considerably better in subsequent tests. This might result from longer lag phases in microwell formats, and by measuring growth endpoints, our screen implicitly accounted for strain adaptation time. Nevertheless, our screen successfully surveyed and narrowed an otherwise large experimental space by highlighting strains of interest. We identified strains more salt-tolerant than model halotolerant yeast *D. hansenii* [60–63] and yeast which may utilize fucose, fucoidan, or alginate as sole carbon source. These are strong candidates for development into chassis for industrial high-salinity fermentation.

### Discovery of unreported fucose and fucoidan metabolism in halotolerant yeast

The growth screens (Table 1) indicated that 17 strains assimilate the monosaccharide L-fucose in high-salinity conditions, 14 of which have previously been unreported. One study reported low growth of *D. hansenii*, *W. anomalus*, *Lachancea thermotolerans*, *Candida tropicalis*, *Kazachstania servazzii*, and *Glactomyces candidus* using fucose as sole carbon source [64]. However, they also found that none of their strains consumed more than 5% of the fucose and that *S. cerevisiae* assimilated it. *S. cerevisiae* is generally regarded as unable to grow on fucose [65, 66], and our screens supported this notion. We also found *W. anomalus* and *L. thermotolerans* did not grow on fucose. It is unknown which yeasts can naturally assimilate fucose, as typical phenotypic profiling for strain characterization does not require testing this [67]. Fucose metabolism is well-understood in bacteria [68, 69] and has recently been elucidated in the filamentous fungi *Trichoderma reesei* [70]. To date, fucose metabolism has only been recombinantly engineered into *S. cerevisiae* [65], and no native catabolic pathways have been explored in yeast. Thus, the overall top performing halotolerant strains from our screen, in particular those that assimilate fucose, may be of interest to explore L-fucose metabolism in yeast.

We also identified multiple strains which may assimilate the algal polysaccharide fucoidan, none of which have been previous reported. High purity sugars are important for growth-based phenotypic screening [71], and we note that commercial fucoidan has unknown purity and could contain other trace carbohydrates. Further careful experiments are needed to confirm utilization of fucoidan as sole carbon source. Similar to fucose, fucodian depolymerization has been explored in bacterial systems [72, 73] and somewhat explored in filamentous fungi such as *Aspergillus niger*, *Penicillium purpurogenum*, and *Fusarium proliferatum* [74, 75]. Because fucoidan-degrading enzymes have not been reported in yeast, the strains in this screen are relevant for studying biochemistry that *S. cerevisiae* does not possess. Although fucoidan is largely composed of L-fucose, it is a highly heterogeneous polymer comprised of other residues such as galactose and glucuronic acid [76–79]. It is unclear in the filamentous fungi examples discussed earlier which monosaccharides are consumed after fucoidan hydrolysis; yeast may similarly be able to degrade fucoidan but not utilize all released monosaccharides. This explains why some strains grow on both fucose and fucoidan while others only grow on one of the two. Regardless, these fucose and fucoidan assimilatory phenotypes in halotolerant yeast offer future opportunities for utilizing fucose and fucoidan from algal biomass.

### Evidence of alginate degradation by halotolerant yeasts utilize alginate

We identified a number of halotolerant yeasts which grow on sodium alginate as carbon source. Alginate metabolism is well studied in bacteria [80–83]. Recent efforts in yeast have focused on engineering *S. cerevisiae* for conversion of alginate to ethanol using primarily bacterial pathways [84–86]. There are reports of alginate assimilation by filamentous fungi [87–90] and by the yeasts *Meyerozyma guilliermondii* [91, 92] and *Rhodotorula* species [93]. Because these studies use alginate-containing YEP-based media to assess alginolytic activity, strain growth alone could be indicative of growth on components in YEP rather than alginate metabolism. Thus, they additionally use semi-quantitative and qualitative methods, DNS and agar visualization respectively, to conclude that strains degrade alginate. A drawback of these methods is they do not directly quantify alginate degradation, an important measurement for accurately assessing product yields from alginate fermentations.

We measured the degradative abilities of select strains in fermentation containing alginate, showing that alginate concentration decreases using HPLC. We compared growth in glucose with media containing both glucose and alginate, as strains grew much better in the combination than in either carbon source individually, and the effects were not additive (Table 1, “subtractions” columns). Similar results were observed during screening in media with both laminarin and alginate as carbon sources. A straightforward explanation is that alginate sources encountered by yeasts in nature, such as seaweeds, contain glucose in some form [52]. Alginate catabolism in bacteria is enhanced by concomitant mannitol assimilation, attributed to intracellular cofactor balances, and these pathways likely evolved to utilize both mannitol and alginate simultaneously available in the environment. Our results showed that alginate was degraded even when glucose had not been fully consumed. We also showed that strains that degraded alginate saw concomitant increases in ethanol yields, glycerol, or both, calculated solely on a glucose basis. To elucidate these mechanisms in yeast, *Debaryomyces* species 1 and *W. anomalus* are strong candidates, degrading approximately 40 and 60% of alginate in the media in 24 hours (Fig. 6). Our use of 1S salt concentrations for these experiments shows these strains can be used for high-salinity alginate fermentations without further efforts to improve halotolerance.

### Top strains have robust metabolisms despite high-salinity

The top three strains from screening, *M. farinosa*, *B. adeninivorans*, and *W. anomalus* (Table 1) were also strong performers in growth rate and ethanol production experiments. The variety of carbon sources and salt concentrations tested highlights strengths and weaknesses of each strain. *B. adeninivorans* was most metabolically flexible of the three; *M. farinosa* and *W. anomalus*, respectively, grew slowly or not at all in xylose (Table 1 and Fig. 2), consistent with literature classification of their xylose assimilatory ability as variable and strain-dependent [67, 94–97]. In contrast, *M. farinosa* highly fermented cellobiose into ethanol and *W. anomalus* was highly halotolerant and alginolytic. Each of *M. farinosa*, *B. adeninivorans*, and *W. anomalus* have been studied for different applications, ranging from glutathione production [98], to lipid production [99], to winemaking [100]. Despite being top strains from screening, these three strains have diverse phenotypes which may be of interest for particular industrial applications.

We measured growth rates and metabolite production of a selection of strains, including *B. adeninivorans* in rich media containing xylose as sole carbon source. In xylose rich media with no added salts (YPX), *B. adeninivorans* grew similarly to *S. stipitis* which is a model yeast for xylose metabolism [40, 101, 102]. *S. stipitis* is known to be salt-sensitive [67, 103, 104], and it generally grew slower already in 1S media, the primary exception being in YPD, and grew very slowly or not at all in media at 3S. The noted exception shows that halotolerance depends on carbon source and nutrient availability [105, 106], likely due to changes to halotolerant pathways and their metabolic burdens, and the metabolite yields for *S. stipitis* corroborate this. Unlike *S. stipitis*, *B. adeninivorans* is known to be halotolerant past 5S salinity [107, 108], and its growth rates decreased far less upon increasing salinity and grew faster than *S. stipitis* in rich media xylose with added salt (YPXS and YPX3S). Trends in xylose minimal media were less clear, and worse growth of these and other strains may generally result from bottlenecks in the pentose phosphate pathway which requires cofactors not contained in the minimal media [43]. Even though *S. stipitis* grew more slowly in YPXS than *B. adeninivorans*, it produced more ethanol in YPX and YPXS and had higher yields in all salinities. The xylose pathway in *B. adeninivorans* is putatively, based on full-genome sequencing and some experimental characterization [109–111], the same as in *S. stipitis* and depicted in Fig. 1a. The oxidation of xylitol to xylulose is a well-studied metabolic bottleneck [42, 112, 113], usually attributed to cofactor redox imbalances, and this may explain why *B. adeninivorans* grows faster but produces less ethanol than *S. stipitis*. Our measurements of high extracellular xylitol titers and yields of *B. adeninivorans* support this hypothesis; moreover, the observed high glycerol production implies that carbon flux making it past the bottleneck are regardless redirected to glycerol production over ethanol. This reasoning may more broadly apply to the other strains tested, which also show low ethanol titers and yields but higher xylitol and glycerol production. Current industrial xylitol production relies on inorganic catalysis which is less sustainable than emerging manufacturing alternatives [42, 54, 114, 115]. Despite high xylitol titers, *B. adeninivorans* yields were actually lower than *C. taylori* in our experiments, and regardless strain engineering would need to be utilized to bring yields closer to the theoretical of 1 g per g of xylose. To our knowledge, none of the strains we tested besides *S. stipitis* have been optimized for xylitol production. *B. adeninivorans* has been explored for ethanol production from lignocellulosic biomass [116], and although it is more halotolerant than *S. stipitis*, our results show that careful flux analyses and metabolic engineering may improve this yeast’s natural capabilities for high-salinity xylose fermentation.

A strength of *M. farinosa* in our experiments was its ability to assimilate cellobiose at high-salinity. Depending on the strain, it has previously been characterized as halotolerant past 5S [104, 117], and we show it grows up to these salinities in YPD and produces nearly as much ethanol in YPD3S as *S. cerevisie* in YPDS. Cellobiose assimilation by *M. farinosa* is generally varies by strain [41, 67]; the strain we tested grows in cellobiose but its halotolerance is media-dependent, and its growth rate changed less in minimal media, but this may be an artifact of generally slower growth in this media. For comparison purposes, *S. stipitis* can again be used well-known for *β*-glucosidase expression necessary for cellobiose assimilation in yeast (Fig. 1a) [40, 67, 118]. Although *S. stipitis* overall grew faster than *M. farinosa*, it was ineffective at fermenting cellobiose to ethanol in contrast to its fermentation of glucose, and this is known to result from increased respiration and flux to acetyl-CoA [119, 120]. Except in YPC3S, *M. farinosa* had larger ethanol titers than all strains tested and yields similar to its performance in glucose fermentations. Other strains were generally less able quickly produce ethanol for likely similar reasons as *S. stipitis*.

We showed *W. anomalus* was highly halotolerant and produced nearly similar ethanol titers and yields in YPD5S as *S. cerevisiae* in YPDS. Moreover, at lower salinities it produces as much as ethanol as *S. cerevisiae* at approximately 80% of the theoretical yield. The high halotolerance of *W. anomalus* is consistent with literature [121], and we additionally show its halotolerance is similar in cellobiose although it generally grows slower and has lower ethano yields. *W. anomalus* has been recently explored for bioethanol production from next-generation feedstocks [122–125], as it has moderate ethanol tolerance and towards biomass hydrolysate inhibitors [97, 126, 127]. Our results showing degradation of alginate by *W. anomalus* make it an attractive candidate for utilization of algal biomass in extremely high-salinity conditions.

### Newly characterized *Debaryomyces* species compare favorably against *D. hansenii*

We characterized the phenotypes of two *Debaryomyces* species, YB-3673 (*D.* sp. 1) and YB-3672 (*D.* sp. 2), and compared them to model halotolerant yeast *D. hansenii* Y-7426 [128–130], showing the two species were more metabolically flexible and more halotolerant in nearly all conditions tested. *Debaryomyces* sp. 1 grew faster than *S. cerevisiae* in glucose minimal media and nearly as fast in YPD, producing almost as much ethanol as *S. cerevisiae*. It had halotolerance comparable to *W. anomalus*, producing lower ethanol titers in YPD5S but maintaining similar yields at all salinities. This latter fact indicates that its halotolerant mechanisms, which we show include increased glycerol production (Figs. 3c and d), are more efficient than other strains. In xylose fermentations, *Debaryomyces* species 1 has similar characteristics to *B. adeninivorans*, producing xylitol but little ethanol. In cellobiose fermentation, the strain was overall worse than *M. farinosa* except at 3S salinity, further showing halotolerance is the primary strength of *Debaryomyces* sp. 1. Generally, *Debaryomyces* sp. 2 characteristics were similar to *Debaryomyces* sp. 1 but was less halotolerant and much weaker cellobiose metabolism. Our results for *D. hansenii* Y-7426 were consistent with recent literature [105], ruling out the possibility that our strain or conditions were problematic. Future experiments should identify the exact species of these strains, and compare them to known *D. hansenii* more metabolically flexible and halotolerant than Y-7426 [131, 132]. Neither of the *Debaryomyces* spp. tested have been published prior in literature, so these results should elevate them as yeasts of biotechnological interest requiring further study for industrial relevance.

### Halotolerance varies with carbon source and medium

The preference of a strain for 0S versus 1S medium salinity depended both on the carbon source used and the richness of the media. Our experiments in cellobiose showed that some strains such as, *Debaryomyces* sp. 1, produce more ethanol and grow faster in rich media with 1S salinity than 0S. In contrast, this strain did not grow faster in 1S for any other medium. An explanation could be that strains evolved to assimilate cellobiose in high-salinity environments, so secreted *β—*glucosidases have highest activity in these conditions. Alternatively, it may be that pathways induced by salt-stress are somehow beneficial to cellobiose catabolic pathways without adding too much additional metabolic burden. We also observed the relative growth rate decrease of *Debaryomyces* sp. 1 upon increasing to 1S salinity was much larger in minimal medium than rich. This may be explained by missing nutrients necessary to effectively activate halotolerant pathways but this requires further study. This reasoning applies more generally, and we observed slower overall growth rates in rich cellobiose media compared to xylose and the reverse trend in minimal media.

### Strains prefer real seawater rather than mimic compositions

Based on growth screens in CSM media (Table. 2), the halotolerant yeasts tested prefer real sweater although they can grow in artificial seawater compositions. This preference cannot be explained merely by locational origin because not all of the tested strains originate from marine environments. Seawater contains trace minerals, which are present in commercial mimics, but also contains trace amino acids, carbohydrates, and vitamins which may benefit strain growth [17, 133–135]. These results may suggest that artifical seawater compositions under-represent the viability of strains. As discussed for the case of alginate metabolism, it is unsurprising that yeasts prefer environments more closely resembling their isolation source, as they have evolved to adapt to those particular conditions. The complexity of natural environments can often be difficult to capture in artificial formulations, in this case, of seawater. This offers a tremendous advantage to utilizing halotolerant yeasts or more generally any halotolerant microbe for seawater fermentations.

### Future directions

This work shows the promise of halotolerant yeasts for industrial high-salinity processes by reporting and characterizing phenotypes, primarily halotolerant metabolism and metabolite production. The implemented screens were semi-quantitative and at small-scale, and although this is not usual for yeast phenotyping [71, 136], limited conclusions can be drawn. Thus, other interesting strains not explored in this work should be more carefully studied. The strain selection identified and examined in this work, such as *B. adeninivorans*, *M. farinosa*, and *W. anomalus*, are strong candidates for future metabolic engineering efforts to further enhance already high native titers and yields. These engineered strains could provide a basis for high-salinity industrial fermentation from next-generation feedstocks such as algal biomass.

## Acknowledgements

Figure 1 and Supplementary figure S1 were created with BioRender.com. Microbial strains used in this work were provided by the USDA-ARS Culture Collection (NRRL) unless otherwise noted.

## Generative AI Statement

Generative AI tools were used for proof-reading and locating literature. All outputs were manually reviewed. The authors presume full responsibility for the contents in this manuscript.

## Notes

### Competing Interest Statement

The authors have declared no competing interest.

### Funding

- Schmidt Sciences

## References

[1] Bhatt, I., Mishra, S.K., Paul, P.K.: Challenges and Opportunities in Biomanufacturing. In: Singh, V., Show, P.L. (eds.) Biomanufacturing for Sustainable Production of Biomolecules, pp. 349–359. Springer. 10.1007/978-981-19-7911-8_18

[2] Arshad, M., Arshad, I., Aslam, H., Sukmawati, D., Anvar, A.H., Shakir, H.A., Khan, M., Franco, M., Irfan, M.: Microbial bioproducts: Current advances, industrial applications, and future perspectives 11(3), 545–560 10.1007/s43994-025-00247-0

[3] Cataldo, A.L., Sissolak, B., Metzger, K., Budzinski, K., Shirokizawa, O., Luchner, M., Jungbauer, A., Satzer, P.: Water related impact of energy: Cost and carbon footprint analysis of water for biopharmaceuticals from tap to waste 8, 100083 10.1016/j.cesx.2020.100083

[4] Ho, S.V., McLaughlin, J.M., Cue, B.W., Dunn, P.J.: Environmental considerations in biologics manufacturing 12(5), 755 10.1039/b927443j

[5] Pothakos, V., Debeer, N., Debonne, I., Rodriguez, A., Starr, J.N., Anderson, T.: Fermentation Titer Optimization and Impact on Energy and Water Consumption during Downstream Processing 41(12), 2358–2365 10.1002/ceat.201800279

[6] Konzock, O., Nielsen, J.: TRYing to evaluate production costs in microbial biotechnology 42(11), 1339–1347 10.1016/j.tibtech.2024.04.007

[7] Surface Water Use in the United States. https://www.usgs.gov/water-science-school/science/surface-water-use-united-states

[8] Siyal, A.W., Gerbens-Leenes, P.W., Vaca-Jiménez, S.D.: Freshwater competition among agricultural, industrial, and municipal sectors in a water-scarce country. Lessons of Pakistan’s fifty-year development of freshwater consumption for other water-scarce countries 29, 100206 10.1016/j.wri.2023.100206

[9] Ben Rouane, D., Ait Errouhi, A., Mghaiouini, R.: Seawater desalination: A review of technologies, environmental impacts, and future perspectives 324, 101578 10.1016/j.dwt.2025.101578

[10] Ethanol Market Size, Share & Growth Report, 2026-2033. https://www.grandviewresearch.com/industry-analysis/ethanol-market

[11] Gerbens-Leenes, W., Hoekstra, A.Y., Meer, T.H.: The water footprint of bioenergy. Proceedings of the National Academy of Sciences 106(25), 10219–10223 (2009) 10.1073/pnas.0812619106

[12] Kyyaly, M.A., Zaky, A.S., Powell, C.D.: Production of Baker’s yeast using seawater-based media 33, 71 10.1016/j.nbt.2016.06.963

[13] Liu, C.-F., Zhang, X.-F., Yu, T.-L., Lee, C.-L.: Utilizing deep ocean water in yeast fermentation for enhanced mineral-rich biomass production and fermentative regulation by proteomics modulation. Heliyon 10(10) (2024) 10.1016/j.heliyon.2024.e31031

[14] Pang, Y., Zhang, H., Wen, H., Wan, H., Wu, H., Chen, Y., Li, S., Zhang, L., Sun, X., Li, B., Liu, X.: Yeast Probiotic and Yeast Products in Enhancing Livestock Feeds Utilization and Performance: An Overview 8(11), 1191 10.3390/jof8111191

[15] Evans, F.D., Critchley, A.T.: Seaweeds for animal production use 26(2), 891–899 10.1007/s10811-013-0162-9

[16] Sapkota, A.R., Lefferts, L.Y., McKenzie, S., Walker, P.: What Do We Feed to Food-Production Animals? A Review of Animal Feed Ingredients and Their Potential Impacts on Human Health 115(5), 663–670 10.1289/ehp.9760

[17] Millero, F.J., Feistel, R., Wright, D.G., McDougall, T.J.: The composition of Standard Seawater and the definition of the Reference-Composition Salinity Scale 55(1), 50–72 10.1016/j.dsr.2007.10.001

[18] Zaky, A.S.: Marine fermentation, the sustainable approach for bioethanol production. EC Microbiology, 25–27 (2017)

[19] Panagopoulos, A., Haralambous, K.-J., Loizidou, M.: Desalination brine disposal methods and treatment technologies - A review 693, 133545 10.1016/j.scitotenv.2019.07.351

[20] Albers, E., Johansson, E., Franzén, C.J., Larsson, C.: Selective suppression of bacterial contaminants by process conditions during lignocellulose based yeast fermentations 4(1), 59 10.1186/1754-6834-4-59

[21] Skinner, K.A., Leathers, T.D.: Bacterial contaminants of fuel ethanol production 31(9), 401–408 10.1007/s10295-004-0159-0

[22] Tan, D., Xue, Y.-S., Aibaidula, G., Chen, G.-Q.: Unsterile and continuous production of polyhydroxybutyrate by Halomonas TD01 102(17), 8130–8136 10.1016/j.biortech.2011.05.068

[23] A Seawater-Based Open and Continuous Process for Polyhydroxyalkanoates Production by Recombinant Halomonas Campaniensis LS21 Grown in Mixed Substrates. https://www.researchgate.net/publication/270441083_A_seawater-based_open_and_continuous_process_for_polyhydroxyalkanoates_production_by_recombinant_Halomonas_campaniensis_LS21_grown_in_mixed_substrates

[24] Ianieva, O.: Halophilic and Halotolerant Yeasts. In: Buzzini, P., Turchetti, B., Yurkov, A. (eds.) Extremophilic Yeasts, pp. 177–213. Springer, Cham (2025). 10.1007/978-3-031-97453-3_4. https://doi.org/10.1007/978-3-031-97453-34

[25] Zajc, J., Zalar, P., Gunde-Cimerman, N.: Yeasts in Hypersaline Habitats. In: Buzzini, P., Lachance, M.-A., Yurkov, A. (eds.) Yeasts in Natural Ecosystems: Diversity, pp. 293–329. Springer, Cham (2017). 10.1007/978-3-319-62683-3_10. https://doi.org/10.1007/978-3-319-62683-310

[26] Gunde-Cimerman, N., Ramos, J., Plemenitaš, A.: Halotolerant and halophilic fungi. Mycological Research (2009) 10.1016/j.mycres.2009.09.002

[27] Gostinčar, C., Gunde-Cimerman, N.: Black yeasts in hypersaline conditions. Applied Microbiology and Biotechnology 108(1), 252 (2024) 10.1007/s00253-024-13052-2

[28] Radecka, D., Mukherjee, V., Mateo, R.Q., Stojiljkovic, M., Foulquié-Moreno, M.R., Thevelein, J.M.: Looking beyond *Saccharomyces* : the potential of non-conventional yeast species for desirable traits in bioethanol fermentation. FEMS Yeast Research 15(6), 053 (2015) 10.1093/femsyr/fov053

[29] Padilla-Garfias, F., Peña, A.: Extremophilic Yeasts as Next-Generation Eukaryotic Models: Mechanisms of Stress Integration, Systems Biology and Biotechnological Applications: A Review. Journal of Fungi 12(2), 92 (2026) 10.3390/jof12020092

[30] Isono, N., Hayakawa, H., Usami, A., Mishima, T., Et., A.: A comparative study of ethanol production by Issatchenkia orientalis strains under stress conditions. Journal of Bioscience and Bioengineering (2012) 10.1016/j.jbiosc.2011.09.004

[31] Turner, W., Greetham, D., Du, C.: The characterisation of Wickerhamomyces anomalus M15, a highly tolerant yeast for bioethanol production using seaweed derived medium. Frontiers in Bioengineering and Biotechnology 10, 1028185 (2022) 10.3389/fbioe.2022.1028185

[32] Breuer, U., Harms, H.: Debaryomyces hansenii — an extremophilic yeast with biotechnological potential. Yeast 23(6), 415–437 (2006) 10.1002/yea.1374. eprint: https://onlinelibrary.wiley.com/doi/pdf/10.1002/yea.1374

[33] Busch, R.J., Vargas-Muñiz, J.M.: Hortaea werneckii. Trends in Microbiology 33(9), 1033–1034 (2025) 10.1016/j.tim.2025.03.003

[34] Tan, S.-I., Liu, Z., Tran, V.G., Martin, T.A., Zhao, H.: Issatchenkia orientalis as a platform organism for cost-effective production of organic acids. Metabolic Engineering 89, 12–21 (2025) 10.1016/j.ymben.2025.02.003

[35] Searchinger, T., Heimlich, R., Houghton, R.A., Dong, F., Et., A.: Use of U.S. Croplands for Biofuels Increases Greenhouse Gases Through Emissions from Land-Use Change 10.1126/science.1151861

[36] Sarwer, A., Hamed, S.M., Osman, A.I., Jamil, F., Al-Muhtaseb, A.H., Alhajeri, N.S., Rooney, D.W.: Algal biomass valorization for biofuel production and carbon sequestration: A review 20(5), 2797–2851 10.1007/s10311-022-01458-1

[37] Chamkalani, A., Zendehboudi, S., Rezaei, N., Hawboldt, K.: A critical review on life cycle analysis of algae biodiesel: Current challenges and future prospects 10.1016/j.rser.2020.110143

[38] Muscat, A., De Olde, E.M., De Boer, I.J.M., Ripoll-Bosch, R.: The battle for biomass: A systematic review of food-feed-fuel competition. Global Food Security 25, 100330 (2020) 10.1016/j.gfs.2019.100330

[39] Sulis, D.B., Lavoine, N., Sederoff, H., Jiang, X., Marques, B.M., Lan, K., Cofre-Vega, C., Barrangou, R., Wang, J.P.: Advances in lignocellulosic feedstocks for bioenergy and bioproducts 16(1), 1244 10.1038/s41467-025-56472-y

[40] Jeffries, T.W., Grigoriev, I.V., Grimwood, J., Laplaza, J.M., Et., A.: Genome sequence of the lignocellulose-bioconverting and xylose-fermenting yeast Pichia stipitis. Nature Biotechnology (2007) 10.1038/nbt1290

[41] Freer, S.N., Skory, C.D., Bothast, R.J.: Yeast ß-Glucosidases and the Saccharification of Cellulosic Biomass

[42] Young, E., Lee, S.-M., Alper, H.: Optimizing pentose utilization in yeast: the need for novel tools and approaches. Biotechnology for Biofuels 3(1), 24 (2010) 10.1186/1754-6834-3-24

[43] Bertels, L.-K., Fernández Murillo, L., Heinisch, J.J.: The Pentose Phosphate Pathway in Yeasts–More Than a Poor Cousin of Glycolysis. Biomolecules 11(5), 725 (2021) 10.3390/biom11050725

[44] Moysés, D.N., Reis, V.C.B., Almeida, J.R.M.d., Moraes, L.M.P.d., Torres, F.A.G.: Xylose Fermentation by Saccharomyces cerevisiae: Challenges and Prospects. International Journal of Molecular Sciences 17(3), 207 (2016) 10.3390/ijms17030207

[45] Nam, K.H.: Engineering Xylose Isomerase for Industrial Applications. Catalysts 14(9), 597 (2024) 10.3390/catal14090597

[46] Qi, X., Zha, J., Liu, G.-G., Zhang, W., Li, B.-Z., Yuan, Y.-J.: Heterologous xylose isomerase pathway and evolutionary engineering improve xylose utilization in Saccharomyces cerevisiae. Frontiers in Microbiology 6, 1165 (2015) 10.3389/fmicb.2015.01165

[47] Plaza, N.L.Y.: Smart Technology and Innovation in Seaweed Aquaculture: A Global Bibliometric and Scientometric Review. Journal of Intelligent Decision Making and Information Science 3(5s), 807–826 (2026) 10.59543/jidmis.v3.1222

[48] García-Poza, S., Leandro, A., Cotas, C., Cotas, J., Marques, J.C., Pereira, L., Gonçalves, A.M.M.: The Evolution Road of Seaweed Aquaculture: Cultivation Technologies and the Industry 4.0. International Journal of Environmental Research and Public Health 17(18), 6528 (2020) 10.3390/ijerph17186528

[49] Global seaweed farming and processing in the past 20 years | Food Production, Processing and Nutrition *|* Springer Nature Link. https://link.springer.com/article/10.1186/s43014-022-00103-2#change-history

[50] Ranjan, D., Singh, S., Singh, A., Misra, V.K., Singh, C.P., Kumar, D.: Recent advancements in sustainable aquaculture: innovative techniques and future prospects. Frontiers in Aquaculture 5 (2026) 10.3389/faquc.2026.1770106

[51] Wang, M., Hu, C., Barnes, B.B., Mitchum, G., Lapointe, B., Montoya, J.P.: The great Atlantic Sargassum belt. Science 365(6448), 83–87 (2019) 10.1126/science.aaw7912

[52] Flores-Contreras, E.A., Araújo, R.G., Rodríguez-Aguayo, A.A., Guzmán-Román, M., García-Venegas, J.C., Nájera-Martínez, E.F., Sosa-Hernández, J.E., Iqbal, H.M.N., Melchor-Martínez, E.M., Parra-Saldivar, R.: Polysaccharides from the Sargassum and Brown Algae Genus: Extraction, Purification, and Their Potential Therapeutic Applications 12(13), 2445 10.3390/plants12132445

[53] Awad, H., Aboul-Enein, H.Y.: A Validated HPLC Assay Method for the Determination of Sodium Alginate in Pharmaceutical Formulations. Journal of Chromatographic Science 51(3), 208–214 (2013) 10.1093/chromsci/bms129

[54] Delgado Arcaño, Y., Valmaña García, O.D., Mandelli, D., Carvalho, W.A., Magalhães Pontes, L.A.: Xylitol: A review on the progress and challenges of its production by chemical route. Catalysis Today 344, 2–14 (2020) 10.1016/j.cattod.2018.07.060

[55] Contador, C.A., Shene, C., Olivera, A., Yoshikuni, Y., Buschmann, A., Andrews, B.A., Asenjo, J.A.: Analyzing redox balance in a synthetic yeast platform to improve utilization of brown macroalgae as feedstock. Metabolic Engineering Communications 2, 76–84 (2015) 10.1016/j.meteno.2015.06.004

[56] Mukherjee, V., Radecka, D., Aerts, G., Verstrepen, K.J., Lievens, B., Thevelein, J.M.: Phenotypic landscape of non-conventional yeast species for different stress tolerance traits desirable in bioethanol fermentation. Biotechnology for Biofuels 10(1), 216 (2017) 10.1186/s13068-017-0899-5

[57] Aguiar-Cervera, J.E., Delneri, D., Severn, O.: A high-throughput screening method for the discovery of Saccharomyces and non-Saccharomyces yeasts with potential in the brewing industry. Engineering Biology 5(3), 72–80 (2021) 10.1049/enb2.12013. eprint: https://ietresearch.onlinelibrary.wiley.com/doi/pdf/10.1049/enb2.12013

[58] Ravichandran, S., R, V.: Solid state and submerged fermentation for the production of bioactive substances: a comparative study. International Journal of Science and Nature 3, 480–486 (2012)

[59] Neagu, S., Stancu, M.M.: Novel Halotolerant Bacteria from Saline Environments: Isolation and Biomolecule Production. BioTech 14(2), 49 (2025) 10.3390/biotech14020049

[60] Sharma, P., Meena, N., Aggarwal, M., Mondal, A.K.: Debaryomyces hansenii, a highly osmotolerant and halo-tolerant yeast, maintains activated Dhog1p in the cytoplasm during its growth under severe osmotic stress. Current Genetics 48(3), 162–170 (2005) 10.1007/s00294-005-0010-9

[61] Salgado, J.M., González-Barreiro, C., Rodríguez-Solana, R., Simal-Gándara, J., Domínguez, J.M., Cortés, S.: Study of the volatile compounds produced by Debaryomyces hansenii NRRL Y-7426 during the fermentation of detoxified concentrated distilled grape marc hemicellulosic hydrolysates. World Journal of Microbiology and Biotechnology 28(11), 3123–3134 (2012) 10.1007/s11274-012-1122-2

[62] Prista, C., Michán, C., Miranda, I.M., Ramos, J.: The halotolerant *Debaryomyces hansenii*, the Cinderella of non-conventional yeasts. Yeast 33(10), 523–533 (2016) 10.1002/yea.3177

[63] Navarrete, C., Frost, A.T., Ramos-Moreno, L., Krum, M.R., Martínez, J.L.: A physiological characterization in controlled bioreactors reveals a novel survival strategy for Debaryomyces hansenii at high salinity. Yeast 38(5), 302–315 (2021) 10.1002/yea.3544

[64] Wu, J., Elliston, A., Le Gall, G., Colquhoun, I.J., Collins, S.R.A., Dicks, J., Roberts, I.N., Waldron, K.W.: Yeast diversity in relation to the production of fuels and chemicals. Scientific Reports 7(1), 14259 (2017) 10.1038/s41598-017-14641-0

[65] Kim, J., Cheong, Y.E., Yu, S., Jin, Y.-S., Kim, K.H.: Strain engineering and metabolic flux analysis of a probiotic yeast Saccharomyces boulardii for metabolizing l-fucose, a mammalian mucin component. Microbial Cell Factories 21(1), 204 (2022) 10.1186/s12934-022-01926-x

[66] Kim, J., Cheong, Y.E., Yu, S., Yun, E.J., Jin, Y.-S., Kim, K.H.: Biosynthesis of L-fucose and L-fuculose using engineered Saccharomyces cerevisiae. Process Biochemistry 132, 152–156 (2023) 10.1016/j.procbio.2023.07.010

[67] Summary of Species Characteristics. In: Kurtzman, C.P., Fell, J.W., Boekhout, T. (eds.) The Yeasts (Fifth Edition), pp. 223–277. Elsevier, London (2011). 10.1016/B978-0-444-52149-1.00165-8. https://www.sciencedirect.com/science/article/pii/B9780444521491001658

[68] Baldomà, L., Aguilar, J.: Metabolism of L-fucose and L-rhamnose in Escherichia coli: aerobic-anaerobic regulation of L-lactaldehyde dissimilation. Journal of Bacteriology 170(1), 416–421 (1988) 10.1128/jb.170.1.416-421.1988

[69] Becerra, J.E., Yebra, M.J., Monedero, V.: An l-Fucose Operon in the Probiotic Lactobacillus rhamnosus GG Is Involved in Adaptation to Gastrointestinal Conditions. Applied and Environmental Microbiology 81(11), 3880–3888 (2015) 10.1128/AEM.00260-15

[70] Zhao, Q., Gao, L., Xu, N., Zhang, X., Qin, Y., Qu, Y., Liu, G.: An l-fucose-responsive transcription factor cross-regulates the expression of a diverse array of carbohydrate-active enzymes in Trichoderma reesei. PLOS Genetics 21(8), 1011815 (2025) 10.1371/journal.pgen.1011815

[71] Kurtzman, C.P., Fell, J.W., Boekhout, T., Robert, V.: Chapter 7 - Methods for Isolation, Phenotypic Characterization and Maintenance of Yeasts. In: Kurtzman, C.P., Fell, J.W., Boekhout, T. (eds.) The Yeasts (Fifth Edition), pp. 87–110. Elsevier, London (2011). 10.1016/B978-0-444-52149-1.00007-0. https://www.sciencedirect.com/science/article/pii/B9780444521491000070

[72] Pérez-Cruz, C., Moraleda-Montoya, A., Liébana, R., Terrones, O., Arrizabalaga, U., García-Alija, M., Lorizate, M., Martínez Gascueña, A., García-Álvarez, I., Nieto-Garai, J.A., Olazar-Intxausti, J., Rodríguez-Colinas, B., Mann, E., Chiara, J.L., Contreras, F.-X., Guerin, M.E., Trastoy, B., Alonso-Sáez, L.: Mechanisms of recalcitrant fucoidan breakdown in marine Planctomycetota. Nature Communications 15, 10906 (2024) 10.1038/s41467-024-55268-w

[73] Barzkar, N., Rungsardthong, V., Tamadoni Jahromi, S., Laraib, Q., Das, R., Babich, O., Sukhikh, S.: A recent update on fucoidonase: source, Isolation methods and its enzymatic activity. Frontiers in Marine Science 10 (2023) 10.3389/fmars.2023.1129982

[74] Rodríguez-Jasso, R.M., Mussatto, S.I., Pastrana, L., Aguilar, C.N., Teixeira, J.A.: Fucoidan-Degrading Fungal Strains: Screening, Morphometric Evaluation, and Influence of Medium Composition. Applied Biochemistry and Biotechnology 162(8), 2177–2188 (2010) 10.1007/s12010-010-8992-2

[75] Shvetsova, S.V., Zhurishkina, E.V., Bobrov, K.S., Ronzhina, N.L., Lapina, I.M., Ivanen, D.R., Gagkaeva, T.Y., Kulminskaya, A.A.: The novel strain Fusarium proliferatum LE1 (RCAM02409) produces -L-fucosidase and arylsulfatase during the growth on fucoidan. Journal of Basic Microbiology 55(4), 471–479 (2015) 10.1002/jobm.201400309

[76] Li, B., Lu, F., Wei, X., Zhao, R.: Fucoidan: Structure and Bioactivity. Molecules 13(8), 1671–1695 (2008) 10.3390/molecules13081671

[77] Luthuli, S., Wu, S., Cheng, Y., Zheng, X., Wu, M., Tong, H.: Therapeutic Effects of Fucoidan: A Review on Recent Studies. Marine Drugs 17(9), 487 (2019) 10.3390/md17090487

[78] Ponce, N.M.A., Stortz, C.A.: A Comprehensive and Comparative Analysis of the Fucoidan Compositional Data Across the Phaeophyceae. Frontiers in Plant Science 11, 556312 (2020) 10.3389/fpls.2020.556312

[79] Jayawardena, T.U., Nagahawatta, D.P., Fernando, I.P.S., Kim, Y.-T., Kim, J.-S., Kim, W.-S., Lee, J.S., Jeon, Y.-J.: A Review on Fucoidan Structure, Extraction Techniques, and Its Role as an Immunomodulatory Agent. Marine Drugs 20(12), 755 (2022) 10.3390/md20120755

[80] Zhang, L., Li, X., Zhang, X., Li, Y., Wang, L.: Bacterial alginate metabolism: an important pathway for bioconversion of brown algae. Biotechnology for Biofuels 14(1), 158 (2021) 10.1186/s13068-021-02007-8

[81] Hay, I.D., Rehman, Z.U., Moradali, M.F., Wang, Y., Rehm, B.H.A.: Microbial alginate production, modification and its applications. Microbial biotechnology 6(6), 637–650 (2013) 10.1111/1751-7915.12076

[82] Cha, Q.-Q., Wang, X.-J., Ren, X.-B., Li, D., Wang, P., Li, P.-Y., Fu, H.-H., Zhang, X.-Y., Chen, X.-L., Zhang, Y.-Z., Xu, F., Qin, Q.-L.: Comparison of Alginate Utilization Pathways in Culturable Bacteria Isolated From Arctic and Antarctic Marine Environments. Frontiers in Microbiology 12 (2021) 10.3389/fmicb.2021.609393

[83] Xu, F., Chen, X.-L., Zhang, Y.-Z.: Alginate catabolic systems in marine bacteria. Current Opinion in Microbiology 83, 102564 (2025) 10.1016/j.mib.2024.102564

[84] Enquist-Newman, M., Faust, A.M.E., Bravo, D.D., Santos, C.N.S., Raisner, R.M., Hanel, A., Sarvabhowman, P., Le, C., Regitsky, D.D., Cooper, S.R., Peereboom, L., Clark, A., Martinez, Y., Goldsmith, J., Cho, M.Y., Donohoue, P.D., Luo, L., Lamberson, B., Tamrakar, P., Kim, E.J., Villari, J.L., Gill, A., Tripathi, S.A., Karamchedu, P., Paredes, C.J., Rajgarhia, V., Kotlar, H.K., Bailey, R.B., Miller, D.J., Ohler, N.L., Swimmer, C., Yoshikuni, Y.: Efficient ethanol production from brown macroalgae sugars by a synthetic yeast platform. Nature 505(7482), 239–243 (2014) 10.1038/nature12771

[85] Takagi, T., Yokoi, T., Shibata, T., Morisaka, H., Kuroda, K., Ueda, M.: Engineered yeast whole-cell biocatalyst for direct degradation of alginate from macroalgae and production of non-commercialized useful monosaccharide from alginate. Applied Microbiology and Biotechnology 100(4), 1723–1732 (2016) 10.1007/s00253-015-7035-x

[86] Takagi, T., Sasaki, Y., Motone, K., Shibata, T., Tanaka, R., Miyake, H., Mori, T., Kuroda, K., Ueda, M.: Construction of bioengineered yeast platform for direct bioethanol production from alginate and mannitol. Applied Microbiology and Biotechnology 101(17), 6627–6636 (2017) 10.1007/s00253-017-8418-y

[87] Santos Silva, M.C., De Farias Silva, C.E., Santos, L.M., Medeiros, J.A., Vieira, R.C., Souza Abud, A.K., Almeida, R.M.R.G., Tonholo, J.: Alginate Lyase Produced by Filamentous Fungus Through Solid State Fermentation Using Sargassum from the Brazilian Coast. Waste and Biomass Valorization 13(6), 2947–2962 (2022) 10.1007/s12649-022-01706-z

[88] Romero-Vargas, A., Cala, K., Blandino, A., Díaz, A.B.: Bioconversion of the invasive seaweed *Rugulopteryx okamurae* into enzymes and polyhydroxyalkanoates. Algal Research 81, 103587 (2024) 10.1016/j.algal.2024.103587

[89] Agabo-García, C., Cahyanto, M.N., Setyaningsih, W., Romero-García, L.I., Álvarez-Gallego, C.J., Blandino, A.: Use of Trichoderma, Aspergillus, and Rhizopus Fungi for the Biological Production of Hydrolytic Enzymes and Uronic Acids from Sargassum Biomass. Fermentation 11(8), 430 (2025) 10.3390/fermentation11080430

[90] Schaumann, K., Weide, G.: Efficiency of uronic acid uptake in marine alginate-degrading fungi. Helgoländer Meeresuntersuchungen 49(1), 159–167 (1995) 10.1007/BF02368346

[91] Zhang, W.: The Isolation and Performance Studies of an Alginate Degrading and Ethanol Producing Strain. Chemical and Biochemical Engineering Quarterly Journal 28(3), 391–398 (2014) 10.15255/CABEQ.2013.1888

[92] Zhang, W.: Alcohol Dehydrogenase of a Novel Algae Fermentation Strain Meyerozyma guilliermondii. Chemical and Biochemical Engineering Quarterly 32(1), 117–123 (2018) 10.15255/CABEQ.2016.836

[93] Noach, M.N., Rensburg, E., Pott, R.W.M., Goosen, N.J.: Bioprospecting for alginate-lyase producing microorganisms for brown seaweed bioprocessing. Journal of Applied Phycology 38(4), 2917–2929 (2026) 10.1007/s10811-026-03926-5

[94] Tolieng, V., Kunthiphun, S., Savarajara, A., Tanasupawat, S.: Diversity of Yeasts and Their Ethanol Production at high Temperature. Journal of Applied Pharmaceutical Science 8(2), 136–142 (2018) 10.7324/JAPS.2018.8221

[95] Jung, E.-H., Bae, Y.-W., Kwun, S.-Y., Park, E.-H., Kim, M.-D.: Isolation of Xylitol-Producing Thermotolerant Yeast Millerozyma farinosa from Nuruk **47**(4), 530–535 (2019) 10.4014/mbl.1902.02006

[96] Thammaket, J., Srimongkol, P., Ekkaphan, P., Thitiprasert, S., Niyomsin, S., Chaisuwan, T., Chirachanchai, S., Thongchul, N.: Isolation, screening, and characterization of the newly isolated osmotolerant yeast Wickerhamomyces anomalus BKK11-4 for the coproduction of glycerol and arabitol. Brazilian Journal of Microbiology 55(3), 2149–2167 (2024) 10.1007/s42770-024-01383-1

[97] Zha, Y., Hossain, A.H., Tobola, F., Sedee, N., Havekes, M., Punt, P.J.: *Pichia anomala* 29X: a resistant strain for lignocellulosic biomass hydrolysate fermentation. FEMS Yeast Research 13(7), 609–617 (2013) 10.1111/1567-1364.12062

[98] Hirono-Hara, Y., Mizutani, Y., Murofushi, K., Iwahara, K., Et., A.: Glutathione fermentation by Millerozyma farinosa using spent coffee grounds extract and seawater. Bioresource Technology Reports (2021) 10.1016/j.biteb.2021.100777

[99] Thomas, S., Sanya, D.R.A., Fouchard, F., Nguyen, H.-V., Kunze, G., Neuvéglise, C., Crutz-Le Coq, A.-M.: Blastobotrys adeninivorans and B. raffinosifermentans, two sibling yeast species which accumulate lipids at elevated temperatures and from diverse sugars. Biotechnology for Biofuels 12, 154 (2019) 10.1186/s13068-019-1492-x

[100] Padilla, B., Gil, J.V., Manzanares, P.: Challenges of the Non-Conventional Yeast Wicker-hamomyces anomalus in Winemaking. Fermentation 4(3), 68 (2018) 10.3390/fermentation4030068

[101] Bolzico, B.C., Racca, S., Khawam, J.N., Leonardi, R.J., Tomassi, A.H., Benzzo, M.T., Comelli, R.N.: Exploring xylose metabolism in non-conventional yeasts: kinetic characterization and product accumulation under different aeration conditions. Journal of Industrial Microbiology and Biotechnology 51, 023 (2024) 10.1093/jimb/kuae023

[102] Krahulec, S., Kratzer, R., Longus, K., Nidetzky, B.: Comparison of Scheffersomyces stipitis strains CBS 5773 and CBS 6054 with regard to their xylose metabolism: implications for xylose fermentation. MicrobiologyOpen 1(1), 64–70 (2012) 10.1002/mbo3.5. eprint: https://onlinelibrary.wiley.com/doi/pdf/10.1002/mbo3.5

[103] Calderón-Ordaz, A.K., Vargas-Tah, A.A., Castro-Montoya, A.J., González-Hernández, J.C., Carmen Chávez-Parga, M.: Arabitol production: influence of acid and salt stress on glycerol fermentation by Komagataella pastoris, Scheffersomyces stipitis, and Pichia kluyveri in a batch system. Biotechnology Letters 48(1), 5 (2025) 10.1007/s10529-025-03673-6

[104] Lages, F., Silva-Graca, M., Lucas, C.: Active glycerol uptake is a mechanism underlying halotolerance in yeasts: a study of 42 species. Microbiology 145(9), 2577–2585 (1999) 10.1099/00221287-145-9-2577

[105] Li, Z., Sharma, N.K., Weintraub, S., Young, E.: Combinatorial Metabolic Engineering of Alkane Biosynthesis in the Osmotolerant Yeast *Debaryomyces hansenii* CBS 767. Biotechnology and Bioengineering, 70350 (2026) 10.1002/bit.70350

[106] Babazadeh, R., Lahtvee, P.-J., Adiels, C.B., Goksör, M., Nielsen, J.B., Hohmann, S.: The yeast osmostress response is carbon source dependent. Scientific Reports 7, 990 (2017) 10.1038/s41598-017-01141-4

[107] Yang, X.-X., Wartmann, T., Stoltenburg, R., Kunze, G.: Halotolerance of the yeast Arxula adeninivorans LS3. Antonie van Leeuwenhoek 77(4), 303–311 (2000) 10.1023/A:1002636606282

[108] Chan, C., Lehmann, M., Tag, K., Lung, M., Gotthard Kunze, Riedel, K., Gruendig, B., Renneberg, R.: Measurement of biodegradable substances using the salt-tolerant yeast Arxula adeninivorans for a microbial sensor immobilized with poly(carbamoyl) sulfonate (PCS) part I: construction and characterization of the microbial sensor. Biosensors and Bioelectronics 14(2), 131–138 (1999) 10.1016/S0956-5663(98)00110-9

[109] Böer, E., Wartmann, T., Schmidt, S., Bode, R., Gellissen, G., Kunze, G.: Characterization of the AXDH gene and the encoded xylitol dehydrogenase from the dimorphic yeast Arxula adeninivorans. Antonie van Leeuwenhoek 87(3), 233–243 (2005) 10.1007/s10482-004-3832-4

[110] Kunze, G., Gaillardin, C., Czernicka, M., Durrens, P., Martin, T., Böer, E., Gabaldón, T., Cruz, J.A., Talla, E., Marck, C., Goffeau, A., Barbe, V., Baret, P., Baronian, K., Beier, S., Bleykasten, C., Bode, R., Casaregola, S., Despons, L., Fairhead, C., Giersberg, M., Gierski, P.P., Hähnel, U., Hartmann, A., Jankowska, D., Jubin, C., Jung, P., Lafontaine, I., Leh-Louis, V., Lemaire, M., Marcet-Houben, M., Mascher, M., Morel, G., Richard, G.-F., Riechen, J., Sacerdot, C., Sarkar, A., Savel, G., Schacherer, J., Sherman, D.J., Stein, N., Straub, M.-L., Thierry, A., Trautwein-Schult, A., Vacherie, B., Westhof, E., Worch, S., Dujon, B., Souciet, J.-L., Wincker, P., Scholz, U., Neuvéglise, C.: The complete genome of Blastobotrys (Arxula) adeninivorans LS3 - a yeast of biotechnological interest. Biotechnology for Biofuels 7, 66 (2014) 10.1186/1754-6834-7-66

[111] Borelli, G., Fiamenghi, M.B., Santos, L.V., Carazzolle, M.F., Pereira, G.A.G., José, J.: Positive Selection Evidence in Xylose-Related Genes Suggests Methylglyoxal Reductase as a Target for the Improvement of Yeasts’ Fermentation in Industry. Genome Biology and Evolution 11(7), 1923–1938 (2019) 10.1093/gbe/evz036

[112] Dos Santos, L.V., Neitzel, T., Lima, C.S., De Carvalho, L.M., De Lima, T.B., Ienczak, J.L., Corrêa, T.L.R., Pereira, G.A.G.: Engineering cellular redox homeostasis to optimize ethanol production in xylose-fermenting Saccharomyces cerevisiae strains. Microbiological Research 290, 127955 (2025) 10.1016/j.micres.2024.127955

[113] Zhu, Y., Zhang, J., Zhu, L., Jia, Z., Li, Q., Xiao, W., Cao, L.: Minimize the Xylitol Production in Saccharomyces cerevisiae by Balancing the Xylose Redox Metabolic Pathway. Frontiers in Bioengineering and Biotechnology 9 (2021) 10.3389/fbioe.2021.639595

[114] Santos, H., Guillen-Lambea, S.: Environmental assessment of xylitol production routes for thermal energy storage applications: A critical review. Renewable and Sustainable Energy Reviews 214, 115532 (2025) 10.1016/j.rser.2025.115532

[115] Pandey, N., Ahmad, D., Hasan, M., Choudhary, D.K., Kumar, A., Tripathi, M.K., Siddiqui, S.A., Shah, M.A.: Current trends in the production of xylitol and paving the way for metabolic engineering in microbes. Biotechnology for Biofuels and Bioproducts 18(1), 106 (2025) 10.1186/s13068-025-02702-w

[116] Kumar, M.S., Vickram, A.S.: Winged sedge grass hydrolysate as a potential substrate for bioethanol production and comparison with nees grass, Ariyalur, India, p. 020139 (2025). 10.1063/5.0259531. https://pubs.aip.org/aip/acp/article-lookup/doi/10.1063/5.0259531

[117] Marešová, L., Sychrová, H.: Physiological characterization of osmotolerant yeastPichia sorbitophila and comparison with a putative synonymPichia farinosa. Folia Microbiologica 48(2), 211–217 (2003) 10.1007/BF02930958

[118] Jeffries, T.W., Van Vleet, J.R.H.: Pichia stipitis genomics, transcriptomics, and gene clusters. Fems Yeast Research 9(6), 793–807 (2009) 10.1111/j.1567-1364.2009.00525.x

[119] Kim, D.-H., Lee, W.-H.: Development of Pichia stipitis Co-fermenting Cellobiose and Xylose Through Adaptive Evolution. Microbiology and Biotechnology Letters 47(4), 565–573 (2019) 10.4014/mbl.1909.09005

[120] Kim, D.-H., Choi, H.-J., Lee, Y.R., Kim, S.-J., Lee, S., Lee, W.-H.: Comprehensive Characterization of Mutant Pichia stipitis Co-Fermenting Cellobiose and Xylose through Genomic and Transcriptomic Analyses. Journal of Microbiology and Biotechnology 32(11), 1485–1495 (2022) 10.4014/jmb.2209.09004

[121] Aibeche, C., Sidhoum, W., Khelil, O., Cherifi, F., Errouane, K., Selami, N., Choubane, S., Senina, A., Mardhi, C., Djabeur, A.: Wickerhamomyces anomalus WO2 inoculation protects Suaeda fruticosa from salt stress by the stimulation of the production of carotenoids and sugars and the augmentation of sodium translocation. Notulae Scientia Biologicae 15(2) (2023)

[122] Batista, A.G., Costa, M.V.A., Cardozo, M.V., Vargas, S.R., Pereira, M.G., D’Ávila, V.d.A., Coelho, J.J., Bragança, C.R.S.: Beyond Saccharomyces: Exploring the Bioethanol Potential of Wickerhamomyces anomalus and Diutina rugosa in Xylose and Glucose Co. Fermentation 11(4), 204 (2025) 10.3390/fermentation11040204

[123] Fathiah, M.F., Hartono, F.D., Astuti, R.I., Listiyowati, S., Meryandini, A.: Bioethanol Production from Non-Conventional Yeasts Wickerhamomyces anomalus (Pichia anomala) and Detection of ADH1 Gene. HAYATI Journal of Biosciences 31(2), 221–228 (2024) 10.4308/hjb.31.2.221-228

[124] Ben Atitallah, I., Ntaikou, I., Antonopoulou, G., Alexandropoulou, M., Brysch-Herzberg, M., Nasri, M., Lyberatos, G., Mechichi, T.: Evaluation of the non-conventional yeast strain Wickerhamomyces anomalus (Pichia anomala) X19 for enhanced bioethanol production using date palm sap as renewable feedstock. Renewable Energy 154, 71–81 (2020) 10.1016/j.renene.2020.03.010

[125] Greetham, D., Adams, J.M., Du, C.: The utilization of seawater for the hydrolysis of macroalgae and subsequent bioethanol fermentation. Scientific Reports 10(1), 9728 (2020) 10.1038/s41598-020-66610-9

[126] Ruyters, S., Mukherjee, V., Verstrepen, K.J., Thevelein, J.M., Willems, K.A., Lievens, B.: Assessing the potential of wild yeasts for bioethanol production. Journal of Industrial Microbiology and Biotechnology 42(1), 39–48 (2015) 10.1007/s10295-014-1544-y

[127] Li, Y., Long, H., Jiang, G., Gong, X., Yu, Z., Huang, M., Guan, T., Guan, Y., Liu, X.: Analysis of the ethanol stress response mechanism in Wickerhamomyces anomalus based on transcriptomics and metabolomics approaches. BMC Microbiology 22(1), 275 (2022) 10.1186/s12866-022-02691-y

[128] Navarrete, C., Estrada, M., Martínez, J.L.: Debaryomyces hansenii: an old acquaintance for a fresh start in the era of the green biotechnology. World Journal of Microbiology & Biotechnology 38(6), 99 (2022) 10.1007/s11274-022-03280-x

[129] Navarrete, C., Sánchez, B.J., Savickas, S., Martínez, J.L.: DebaryOmics: an integrative –omics study to understand the halophilic behaviour of Debaryomyces hansenii. Microbial Biotechnology 15(4), 1133–1151 (2022) 10.1111/1751-7915.13954

[130] Prista, C., Michán, C., Miranda, I.M., Ramos, J.: The halotolerant Debaryomyces hansenii, the Cinderella of non-conventional yeasts. Yeast 33(10), 523–533 (2016) 10.1002/yea.3177. _eprint: https://onlinelibrary.wiley.com/doi/pdf/10.1002/yea.3177

[131] Kumar, S., Randhawa, A., Ganesan, K., Raghava, G.P.S., Mondal, A.K.: Draft Genome Sequence of Salt-Tolerant Yeast Debaryomyces hansenii var. hansenii MTCC 234. Eukaryotic Cell 11(7), 961–962 (2012) 10.1128/EC.00137-12

[132] Fermentation behavior of an osmotolerant yeast D. hansenii for Xylitol production. https://aiche.onlinelibrary.wiley.com/doi/epdf/10.1002/btpr.1630?saml_referrer

[133] Grosse, J., Nöthig, E.-M., Torres-Valdés, S., Engel, A.: Summertime Amino Acid and Carbohydrate Patterns in Particulate and Dissolved Organic Carbon Across Fram Strait. Frontiers in Marine Science 8 (2021) 10.3389/fmars.2021.684675

[134] Tatsumoto, M., Williams, W., Prescott, J., Hood, D.: Amino acids in samples of surface sea water. Journal of Marine Research 19(2) (1961)

[135] Sañudo-Wilhelmy, S.A., Gómez-Consarnau, L., Suffridge, C., Webb, E.A.: The Role of B Vitamins in Marine Biogeochemistry. Annual Review of Marine Science 6, 339–367 (2014) 10.1146/annurev-marine-120710-100912

[136] Jung, P.P., Christian, N., Kay, D.P., Skupin, A., Linster, C.L.: Protocols and Programs for High-Throughput Growth and Aging Phenotyping in Yeast. PLoS ONE 10(3), 0119807 (2015) 10.1371/journal.pone.0119807

