## Supplementary Tables and Figures for "Characterization of Halotolerant Yeasts as Platforms for Sustainable, High-salinity Industrial Fermentation"

Corresponding author: javalos@princeton.edu


### Contents



| | | |
| --- | --- | --- |
| Table S1 | Commercial seawater mimics high-throughput screening results | 2 |
| Table S2 | High-throughput screening data scoring weights | 3 |
| Figure S1 | Schematic of high-throughput screening workflow | 4 |
| Figure S2 | Acetate production in YPD | 5 |
| Figure S3 | Glycerol production in YPX | 6 |
| Figure S4 | Ethanol production in ISMX | 7 |
| Figure S4 | Ethanol production in ISMC | 8 |

**Table S1** Commercial seawater mimics high-throughput screening results (Table 2 continued)

| Overall | | | | Atlantic Seawater | | | | | | | Artificial Seawater | | | | | Inst. Ocean | | | CSS | | | | | |
|---|---|---|---|---|---|---|---|---|---|---|---|---|---|---|---|---|---|---|---|---|---|---|---|---|
| **Rank†** | **Score†** | **Species/Strain *** | Salinity (S)^ | 1 | 1 | 1 | 2 | 2 | 2 | **ASW** | 1 | 2 | 3 | 5 | **RSW** | 1 | 1 | 1 | 1 | 1 | 2 | **Mimics** | **CSM Subscore** | **CSM Halotolerance** |
| | | | N & P≠ | ✓ | | ✓ | ✓ | | ✓ | | ✓ | ✓ | ✓ | ✓ | | ✓ | | ✓ | ✓ | ✓ | ✓ | | | |
| | | | Glucose | | ✓ | ✓ | | ✓ | ✓ | | ✓ | ✓ | ✓ | ✓ | | | ✓ | ✓ | | ✓ | ✓ | | | |
| **36.** | **61** | *Kwoniella mangroviensis* | Y-48353 | - | - | - | - | - | + | 17 | - | - | - | - | 0 | - | - | - | - | - | - | 0 | 6 | 10 |
| **37.** | **57** | *Yarrowia lipolytica* | Y-9635 | - | - | + | - | - | + | 33 | + | - | - | - | 25 | - | - | + | - | + | - | 15 | 31 | 30 |
| **38.** | **54** | *Candida viswanathii* | Y-6660 | + | - | + | - | - | - | 33 | ++ | + | - | - | 150 | - | - | - | - | - | - | 35 | 50 | 40 |
| **39.** | **54** | *Debaryomyces nepalensis* | Y-7534 | + | - | + | + | - | + | 67 | - | + | - | - | 25 | + | - | + | + | + | + | 30 | 63 | 45 |
| **40.** | **54** | *Aureobasidium pullulans* | Y-12972 | - | + | + | - | - | + | 50 | + | + | - | - | 50 | + | + | + | - | + | - | 25 | 56 | 40 |
| **41.** | **54** | *Debaryomyces* species | YB-3674 | + | - | + | - | - | + | 50 | ++ | ++ | - | - | 250 | - | - | + | + | + | + | 95 | 106 | 110 |
| **42.** | **50** | *Rhodotorula toruloides* | Y-1091 | - | + | + | - | - | + | 50 | + | + | - | - | 50 | + | + | + | - | + | + | 35 | 63 | 50 |
| **43.** | **50** | *Debaryomyces hansenii* | Y-7426 | + | - | + | - | - | + | 50 | + | - | - | - | 25 | - | - | - | - | - | - | 5 | 25 | 20 |
| **44.** | **50** | *Rhodotorula mucilaginosa* | Y-27053 | + | + | + | - | - | + | 67 | - | - | - | - | 0 | + | + | ++ | + | ++ | + | 60 | 113 | 75 |
| **45.** | **43** | *Komagataella phaffii* | Y-11430 | + | - | + | + | - | + | 67 | + | - | - | - | 25 | + | - | + | + | + | - | 15 | 56 | 30 |
| **46.** | **43** | *Lipomyces tetrasporus* | Y-11562 | - | + | + | - | - | - | 33 | - | - | - | + | 25 | - | - | - | - | - | - | 40 | 19 | 35 |
| **47.** | **39** | *Metschnikowia krissii* | Y-5390 | + | - | + | + | - | + | 67 | + | + | + | - | 75 | + | - | + | + | + | + | 60 | 75 | 70 |
| **48.** | **39** | *Scheffersomyces stipitis* | Y-11545 | - | + | + | - | - | + | 50 | + | - | - | - | 25 | - | - | + | - | + | - | 15 | 38 | 30 |
| **49.** | **39** | *Kluyveromyces aestuarii* | Y-17687 | - | - | + | - | - | + | 33 | + | + | - | - | 50 | + | - | + | + | + | - | 25 | 50 | 40 |
| **50.** | **39** | *Sporobolomyces salmonicolor* | Y-12936 | - | + | - | - | + | - | 33 | - | - | + | - | 25 | + | - | - | - | - | - | 25 | 25 | 20 |
| **51.** | **36** | *Rhodosporidiobolus fluvialis* | Y-12922 | - | - | + | - | - | + | 33 | - | - | - | - | 0 | + | + | - | + | + | - | 5 | 38 | 20 |
| **52.** | **36** | *Cutaneotrichosporon curvatus* | YB-775 | + | - | + | - | - | + | 50 | - | - | - | - | 0 | + | - | + | - | + | + | 20 | 44 | 35 |
| **53.** | **36** | *Candida taylori* | Y-27213 | + | + | + | - | - | + | 67 | + | - | - | - | 25 | + | + | + | + | + | - | 15 | 63 | 30 |
| **54.** | **36** | *Lipomyces starkeyi* | Y-11557 | - | - | - | - | - | - | 0 | - | - | - | - | 0 | - | - | - | - | - | - | 0 | 0 | 0 |
| **55.** | **32** | *Rhodotorula diobovata* | Y-9072 | + | + | + | + | + | + | 100 | - | - | - | - | 0 | + | - | ++ | + | + | + | 40 | 94 | 55 |
| **56.** | **32** | *Cutaneotrichosporon curvatus* | Y-1511 | - | - | + | + | - | + | 50 | - | - | - | - | 0 | - | - | - | - | - | - | 0 | 19 | 15 |
| **57.** | **32** | *Cyberlindnera xylosilytica* | Y-63739 | + | - | + | - | - | + | 50 | - | - | - | - | 0 | + | - | + | - | + | - | 10 | 38 | 25 |
| **58.** | **32** | *Cyberlindnera jadinii* | Y-17140 | + | - | + | - | - | + | 50 | + | - | - | - | 25 | + | - | + | + | + | - | 15 | 50 | 30 |
| **59.** | **32** | *Rhodotorula toruloides* | Y-1588 | + | + | - | - | - | + | 50 | + | + | - | - | 50 | - | - | + | - | + | - | 25 | 44 | 35 |
| **60.** | **29** | *Debaryomyces fabryi* | Y-17914 | - | - | + | - | - | - | 17 | - | - | - | - | 0 | + | - | - | + | - | - | 0 | 19 | 5 |
| **61.** | **29** | *Cystobasidium pallidum* | Y-9051 | + | - | + | - | - | - | 33 | - | - | - | - | 0 | - | - | - | - | - | - | 0 | 13 | 5 |
| **62.** | **29** | *Sporobolomyces salmonicolor* | Y-12936 | - | + | - | - | + | - | 33 | - | - | + | - | 25 | + | - | - | - | - | - | 25 | 25 | 20 |
| **63.** | **29** | *Saccharomyces cerevisiae* | CEN.PK2 | - | - | + | - | - | + | 33 | - | - | - | - | 0 | - | - | - | - | - | - | 0 | 13 | 15 |
| **64.** | **25** | *Lachancea thermotolerans* | Y-82819 | - | - | + | - | + | + | 50 | - | - | - | - | 0 | - | - | - | - | - | - | 0 | 19 | 15 |
| **65.** | **21** | *Barnettozyma salicaria* | Y-6780 | + | - | + | - | - | + | 50 | - | - | - | - | 0 | + | - | + | + | + | - | 10 | 44 | 25 |
| **66.** | **21** | *Cyberlindnera rhodanensis* | Y-11535 | - | - | - | - | - | - | 0 | - | - | - | - | 0 | - | - | + | - | + | - | 10 | 13 | 10 |
| **67.** | **18** | *Debaryomyces* species | YB-3673 | + | - | + | - | - | + | 50 | - | - | - | - | 0 | + | - | + | + | + | + | 20 | 50 | 35 |
| **68.** | **11** | *Kazachstania yasuniensis* | Y-63766 | - | - | - | - | - | - | 0 | - | - | - | - | 0 | - | - | - | - | - | - | 0 | 0 | 0 |
| **69.** | **11** | *Cyberlindnera fabianii* | Y-2167 | + | - | + | - | - | - | 33 | - | - | - | - | 0 | - | - | - | - | - | - | 0 | 13 | 5 |
| **70.** | **7** | *Cyberlindnera jadinii* | Y-7586 | + | - | + | - | - | - | 33 | - | - | - | - | 0 | - | - | - | - | - | - | 0 | 13 | 5 |
| **71.** | **7** | *Naumovozyma castellii* | Y-48898 | - | - | - | - | - | - | 0 | - | - | - | - | 0 | - | - | - | - | - | - | 0 | 0 | 0 |
| **72.** | **4** | *Candidozyma haemuli* | Y-27926 | - | - | + | - | - | - | 17 | - | - | - | - | 0 | - | - | - | - | - | - | 0 | 6 | 5 |
| **73.** | **4** | *Naumovozyma castellii* | Y-12630 | - | - | - | - | - | - | 0 | - | - | - | - | 0 | - | - | - | - | - | - | 0 | 0 | 0 |
| **74.** | **4** | *Pichia terricola* | Y-7549 | - | - | - | - | - | - | 0 | - | - | - | - | 0 | - | - | - | - | - | - | 0 | 0 | 0 |
| **75.** | **0** | *Yarrowia lipolytica* | Y-147 | - | - | - | - | - | - | 0 | - | - | - | - | 0 | - | - | - | - | - | - | 0 | 0 | 0 |
| **76.** | **0** | *Debaryomyces castelli* | Y-7423 | - | - | - | - | - | - | 0 | - | - | - | - | 0 | - | - | - | - | - | - | 0 | 0 | 0 |
| **77.** | **0** | *Tetrapisispora phaffii* | Y-8282 | - | - | - | - | - | - | 0 | - | - | - | - | 0 | - | - | - | - | - | - | 0 | 0 | 0 |
| **78.** | **0** | *Ogataea polymorpha* | Y-177 | - | - | - | - | - | - | 0 | - | - | - | - | 0 | - | - | - | - | - | - | 0 | 0 | 0 |
| **79.** | **0** | *Filobasidium* species | Y-1741 | + | - | - | - | - | - | 17 | - | - | - | - | 0 | - | - | - | - | - | - | 0 | 6 | 0 |
| **80.** | **0** | *Sakaguchia dacryoidea* | Y-9905 | - | - | - | - | - | - | 0 | - | - | - | - | 0 | - | - | - | - | - | - | 0 | 0 | 0 |
| **81.** | **0** | *Vanderwaltozyma polyspora* | Y-8283 | - | - | - | - | - | - | 0 | - | - | - | - | 0 | - | - | - | - | - | - | 0 | 0 | 0 |
| **82.** | **0** | *Papiliotrema mangaliensis* | Y-48462 | + | - | - | - | - | - | 17 | - | - | - | - | 0 | - | - | - | - | - | - | 0 | 6 | 0 |

* strain designations are NRRL numbers unless otherwise noted
† overall score and overall rank determined by considering growth in all non-rich media tested, including those not shown in this table; the subscores only include those media shown in this table (see scoring details in methods)
^ salinity notation, $n$S denotes $n$ equivalents of seawater salt concentration
$ counts number of unique carbon sources a strain grew in
white/-, no growth; light blue/+, growth; dark blue/++, good growth; purple/+++, exceptional growth
abbreviations: Glu. = Glucose, Lam. = Laminarin, Alg. = Alginate, Fuc. = Fucoidan, morph. = morphology, var. = variant

**Table S2** High-throughput screening data scoring weights.

| | Subscore Name | Glucose 1S | Glucose 2S | Glucose 3S | Glucose 5S | Xylose | Cellobiose | Mannitol | Sucrose | Lactose | Galactose | Glycerol | Fucose |
|---|---|---|---|---|---|---|---|---|---|---|---|---|---|
| | **Score** | 3.6 | 3.6 | 3.6 | 3.6 | 3.6 | 3.6 | 3.6 | 3.6 | 3.6 | 3.6 | 3.6 | 3.6 |
| | **Rich Media** | 0.0 | 0.0 | 0.0 | 0.0 | 0.0 | 0.0 | 0.0 | 0.0 | 0.0 | 0.0 | 0.0 | 0.0 |
| **In-house Seawater** | **ISM Subscore** | 4.8 | 4.8 | 4.8 | 4.8 | 4.8 | 4.8 | 4.8 | 4.8 | 4.8 | 4.8 | 4.8 | 4.8 |
| | **Halotolerance** | 5.0 | 15.0 | 30.0 | 50.0 | 0.0 | 0.0 | 0.0 | 0.0 | 0.0 | 0.0 | 0.0 | 0.0 |
| | **Metabolism** | 0.0 | 0.0 | 0.0 | 0.0 | 5.3 | 5.3 | 5.3 | 5.3 | 5.3 | 5.3 | 5.3 | 5.3 |
| | **Land Biomass** | 20.0 | 0.0 | 0.0 | 0.0 | 20.0 | 20.0 | 0.0 | 0.0 | 0.0 | 20.0 | 0.0 | 20.0 |
| | **Marine Biomass** | 10.0 | 0.0 | 0.0 | 0.0 | 0.0 | 0.0 | 10.0 | 0.0 | 0.0 | 0.0 | 0.0 | 10.0 |
| | **Algal Mixes** | 0.0 | 0.0 | 0.0 | 0.0 | 0.0 | 0.0 | 0.0 | 0.0 | 0.0 | 0.0 | 0.0 | 0.0 |
| | **1st Generation** | 50.0 | 0.0 | 0.0 | 0.0 | 0.0 | 0.0 | 0.0 | 50.0 | 0.0 | 0.0 | 0.0 | 0.0 |
| | **2nd Generation** | 6.3 | 0.0 | 0.0 | 0.0 | 6.3 | 6.3 | 6.3 | 6.3 | 6.3 | 6.3 | 6.3 | 6.3 |
| **Commerical Seawater** | **CSM Subscore** | 0.0 | 0.0 | 0.0 | 0.0 | 0.0 | 0.0 | 0.0 | 0.0 | 0.0 | 0.0 | 0.0 | 0.0 |
| | **ASW** | 0.0 | 0.0 | 0.0 | 0.0 | 0.0 | 0.0 | 0.0 | 0.0 | 0.0 | 0.0 | 0.0 | 0.0 |
| | **RSW** | 0.0 | 0.0 | 0.0 | 0.0 | 0.0 | 0.0 | 0.0 | 0.0 | 0.0 | 0.0 | 0.0 | 0.0 |
| | **Halotolerance** | 0.0 | 0.0 | 0.0 | 0.0 | 0.0 | 0.0 | 0.0 | 0.0 | 0.0 | 0.0 | 0.0 | 0.0 |
| | **Mimics** | 0.0 | 0.0 | 0.0 | 0.0 | 0.0 | 0.0 | 0.0 | 0.0 | 0.0 | 0.0 | 0.0 | 0.0 |

| Subscore Name | Lam. | Lam + Glu. | Alg. | Alg + Glu. | Fuc. | Fuc + Glu. | Lam + Alg. | MBD | YPD | (Lam + Glu) - Glu. | (Alg + Glu) - Glu. | (Fuc + Glu) - Glu. | (Lam + Alg) - Lam. |
|---|---|---|---|---|---|---|---|---|---|---|---|---|---|
| **Score** | 3.6 | 3.6 | 3.6 | 3.6 | 3.6 | 3.6 | 3.6 | 0.0 | 0.0 | 0.0 | 0.0 | 0.0 | 0.0 |
| **Rich Media** | 0.0 | 0.0 | 0.0 | 0.0 | 0.0 | 0.0 | 0.0 | 2.0 | 8.0 | 0.0 | 0.0 | 0.0 | 0.0 |
| **ISM Subscore** | 4.8 | 4.8 | 4.8 | 4.8 | 4.8 | 4.8 | 4.8 | 0.0 | 0.0 | 2.4 | 2.4 | 2.4 | 2.4 |
| **Halotolerance** | 0.0 | 0.0 | 0.0 | 0.0 | 0.0 | 0.0 | 0.0 | 0.0 | 0.0 | 0.0 | 0.0 | 0.0 | 0.0 |
| **Metabolism** | 5.3 | 5.3 | 5.3 | 5.3 | 5.3 | 5.3 | 5.3 | 0.0 | 0.0 | 5.3 | 5.3 | 5.3 | 5.3 |
| **Land Biomass** | 0.0 | 0.0 | 0.0 | 0.0 | 0.0 | 0.0 | 0.0 | 0.0 | 0.0 | 0.0 | 0.0 | 0.0 | 0.0 |
| **Marine Biomass** | 10.0 | 0.0 | 10.0 | 0.0 | 10.0 | 0.0 | 0.0 | 0.0 | 0.0 | 10.0 | 10.0 | 10.0 | 10.0 |
| **Algal Mixes** | 0.0 | 0.0 | 0.0 | 0.0 | 0.0 | 0.0 | 0.0 | 0.0 | 0.0 | 25.0 | 25.0 | 25.0 | 25.0 |
| **1st Generation** | 0.0 | 0.0 | 0.0 | 0.0 | 0.0 | 0.0 | 0.0 | 0.0 | 0.0 | 0.0 | 0.0 | 0.0 | 0.0 |
| **2nd Generation** | 6.3 | 0.0 | 6.3 | 0.0 | 6.3 | 0.0 | 0.0 | 0.0 | 0.0 | 6.3 | 6.3 | 6.3 | 6.3 |
| **CSM Subscore** | 0.0 | 0.0 | 0.0 | 0.0 | 0.0 | 0.0 | 0.0 | 0.0 | 0.0 | 0.0 | 0.0 | 0.0 | 0.0 |
| **ASW** | 0.0 | 0.0 | 0.0 | 0.0 | 0.0 | 0.0 | 0.0 | 0.0 | 0.0 | 0.0 | 0.0 | 0.0 | 0.0 |
| **RSW** | 0.0 | 0.0 | 0.0 | 0.0 | 0.0 | 0.0 | 0.0 | 0.0 | 0.0 | 0.0 | 0.0 | 0.0 | 0.0 |
| **Halotolerance** | 0.0 | 0.0 | 0.0 | 0.0 | 0.0 | 0.0 | 0.0 | 0.0 | 0.0 | 0.0 | 0.0 | 0.0 | 0.0 |
| **Mimics** | 0.0 | 0.0 | 0.0 | 0.0 | 0.0 | 0.0 | 0.0 | 0.0 | 0.0 | 0.0 | 0.0 | 0.0 | 0.0 |

| | Atlantic Seawater | | | | | | Inst. Ocean | | | CSS | | | Artificial Seawater | | | | Subscore Name | |
|---|---|---|---|---|---|---|---|---|---|---|---|---|---|---|---|---|---|---|
| Salinity(S) | 1 | 1 | 1 | 2 | 2 | 2 | 1 | 1 | 1 | 1 | 1 | 2 | 1 | 2 | 3 | 5 | | |
| N & P | ✓ | | ✓ | ✓ | | ✓ | ✓ | | ✓ | ✓ | ✓ | ✓ | ✓ | ✓ | ✓ | ✓ | | |
| Glucose | | ✓ | ✓ | | ✓ | ✓ | | ✓ | ✓ | | ✓ | ✓ | ✓ | ✓ | ✓ | ✓ | | |
| | 0.0 | 0.0 | 3.6 | 0.0 | 0.0 | 3.6 | 0.0 | 0.0 | 3.6 | 0.0 | 3.6 | 3.6 | 3.6 | 3.6 | 3.6 | 3.6 | **Score** | |
| | 0.0 | 0.0 | 0.0 | 0.0 | 0.0 | 0.0 | 0.0 | 0.0 | 0.0 | 0.0 | 0.0 | 0.0 | 0.0 | 0.0 | 0.0 | 0.0 | **Rich Media** | |
| | 0.0 | 0.0 | 0.0 | 0.0 | 0.0 | 0.0 | 0.0 | 0.0 | 0.0 | 0.0 | 0.0 | 0.0 | 0.0 | 0.0 | 0.0 | 0.0 | **ISM Subscore** | **In-house Seawater** |
| | 0.0 | 0.0 | 0.0 | 0.0 | 0.0 | 0.0 | 0.0 | 0.0 | 0.0 | 0.0 | 0.0 | 0.0 | 0.0 | 0.0 | 0.0 | 0.0 | **Halotolerance** | |
| | 0.0 | 0.0 | 0.0 | 0.0 | 0.0 | 0.0 | 0.0 | 0.0 | 0.0 | 0.0 | 0.0 | 0.0 | 0.0 | 0.0 | 0.0 | 0.0 | **Metabolism** | |
| | 0.0 | 0.0 | 0.0 | 0.0 | 0.0 | 0.0 | 0.0 | 0.0 | 0.0 | 0.0 | 0.0 | 0.0 | 0.0 | 0.0 | 0.0 | 0.0 | **Land Biomass** | |
| | 0.0 | 0.0 | 0.0 | 0.0 | 0.0 | 0.0 | 0.0 | 0.0 | 0.0 | 0.0 | 0.0 | 0.0 | 0.0 | 0.0 | 0.0 | 0.0 | **Marine Biomass** | |
| | 0.0 | 0.0 | 0.0 | 0.0 | 0.0 | 0.0 | 0.0 | 0.0 | 0.0 | 0.0 | 0.0 | 0.0 | 0.0 | 0.0 | 0.0 | 0.0 | **Algal Mixes** | |
| | 0.0 | 0.0 | 0.0 | 0.0 | 0.0 | 0.0 | 0.0 | 0.0 | 0.0 | 0.0 | 0.0 | 0.0 | 0.0 | 0.0 | 0.0 | 0.0 | **1st Generation** | |
| | 0.0 | 0.0 | 0.0 | 0.0 | 0.0 | 0.0 | 0.0 | 0.0 | 0.0 | 0.0 | 0.0 | 0.0 | 0.0 | 0.0 | 0.0 | 0.0 | **2nd Generation** | |
| | 6.3 | 6.3 | 6.3 | 6.3 | 6.3 | 6.3 | 6.3 | 6.3 | 6.3 | 6.3 | 6.3 | 6.3 | 6.3 | 6.3 | 6.3 | 6.3 | **CSM Subscore** | **Commerical Seawate** |
| | 16.7 | 16.7 | 16.7 | 16.7 | 16.7 | 16.7 | 0.0 | 0.0 | 0.0 | 0.0 | 0.0 | 0.0 | 0.0 | 0.0 | 0.0 | 0.0 | **ASW** | |
| | 0.0 | 0.0 | 0.0 | 0.0 | 0.0 | 0.0 | 0.0 | 0.0 | 0.0 | 0.0 | 0.0 | 0.0 | 25.0 | 25.0 | 25.0 | 25.0 | **RSW** | |
| | 0.0 | 0.0 | 5.0 | 0.0 | 0.0 | 10.0 | 0.0 | 0.0 | 5.0 | 0.0 | 5.0 | 10.0 | 5.0 | 10.0 | 20.0 | 30.0 | **Halotolerance** | |
| | 0.0 | 0.0 | 0.0 | 0.0 | 0.0 | 0.0 | 0.0 | 0.0 | 5.0 | 0.0 | 5.0 | 10.0 | 5.0 | 10.0 | 25.0 | 40.0 | **Mimics** | |

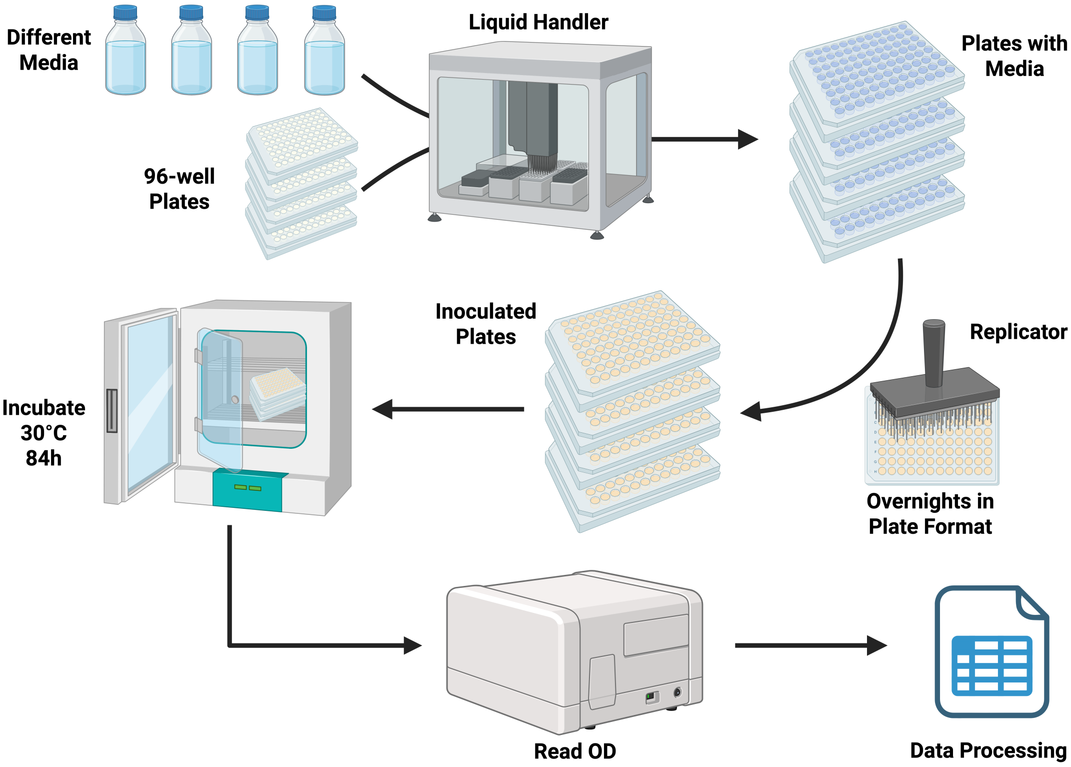


**Fig. S1** Schematic of high-throughput screening workflow. Liquid handler automates media distribution and filling process. Custom-protocol written to fill up to 36 96-well plates in one run. All remaining shown steps are manual.

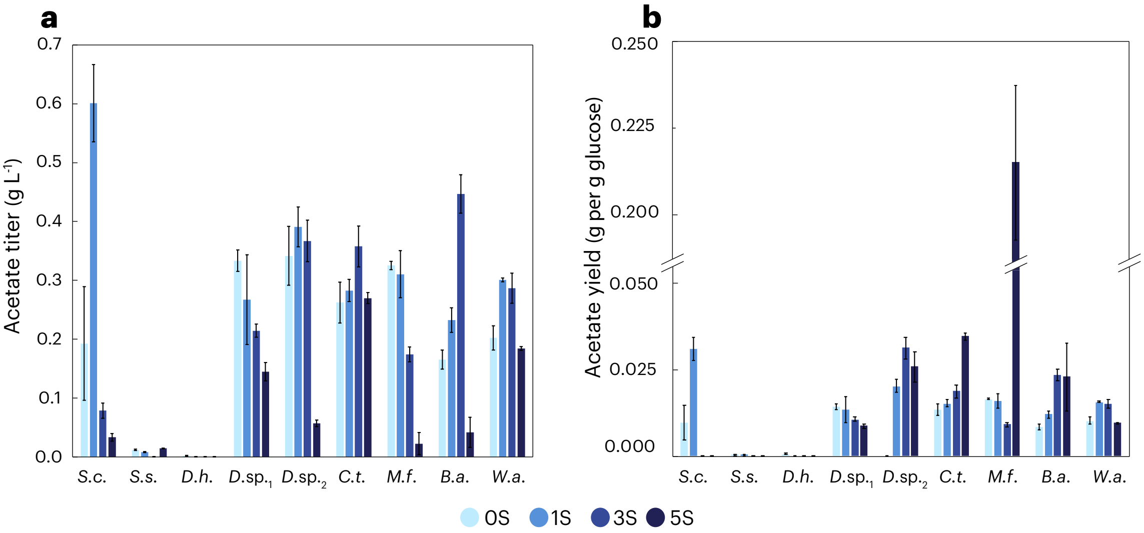


**Fig. S2** Acetate production of selected strains at increasing salt concentration in YEP rich media with glucose as carbon source (YPD) after 48 hours of fermentation. (a) Acetate titers. (b) Acetate yields. All data are shown as mean values of three replicates; error bars represent standard deviation of three replicates.

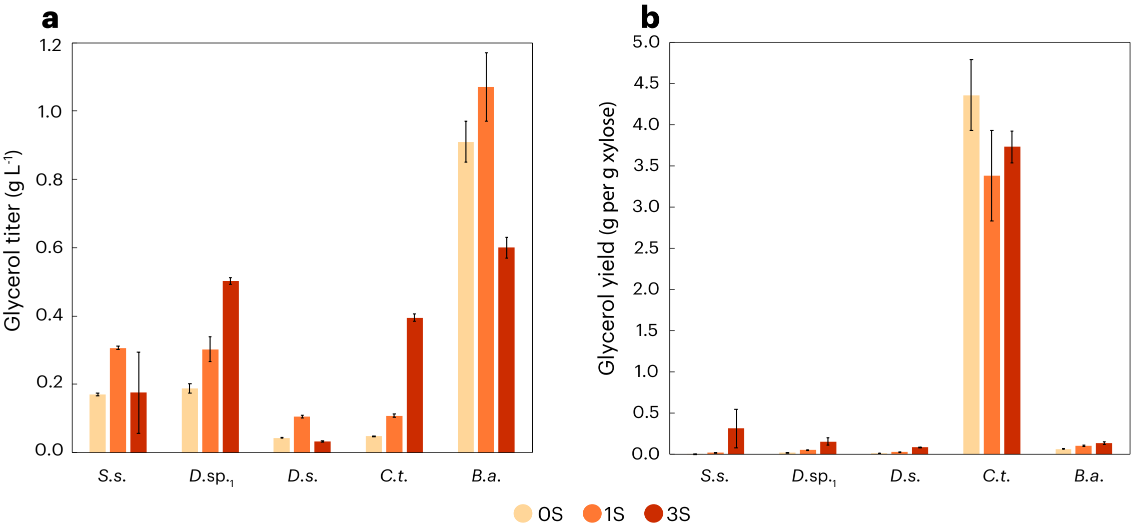


**Fig. S3** Glycerol production of selected strains at increasing salt concentration in YEP rich media with xylose as carbon source (YPX) after 48 hours of fermentation. (a) Glycerol titers. (b) Glycerol yields. All data are shown as mean values of three replicates; error bars represent standard deviation of three replicates.

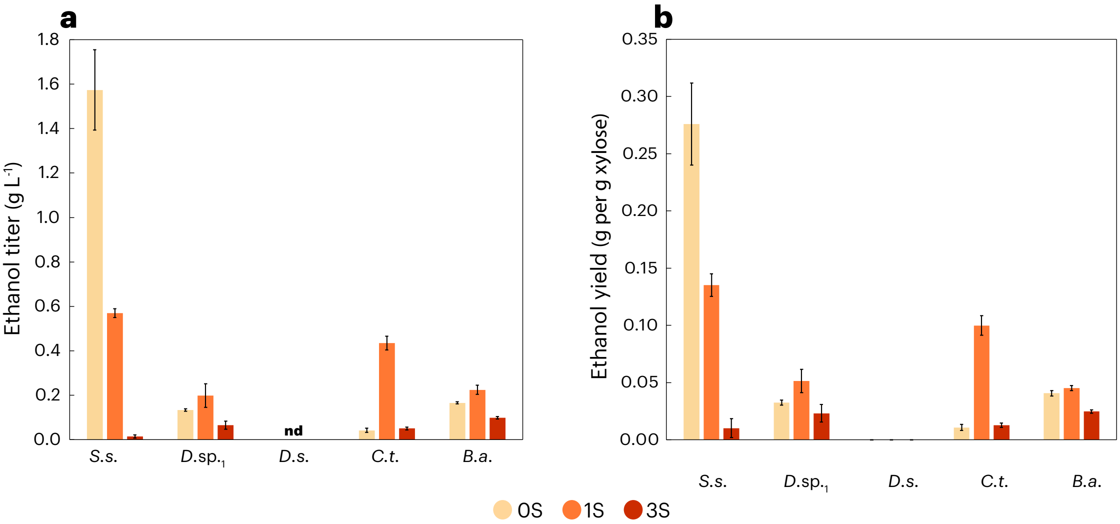


**Fig. S4** Ethanol production of selected strains at increasing salt concentration in ISM minimal media with xylose as carbon source (ISMX) after 60 hours of fermentation. (a) Ethanol titers. (b) Ethanol yields. All data are shown as mean values of three replicates; error bars represent standard deviation of three replicates.

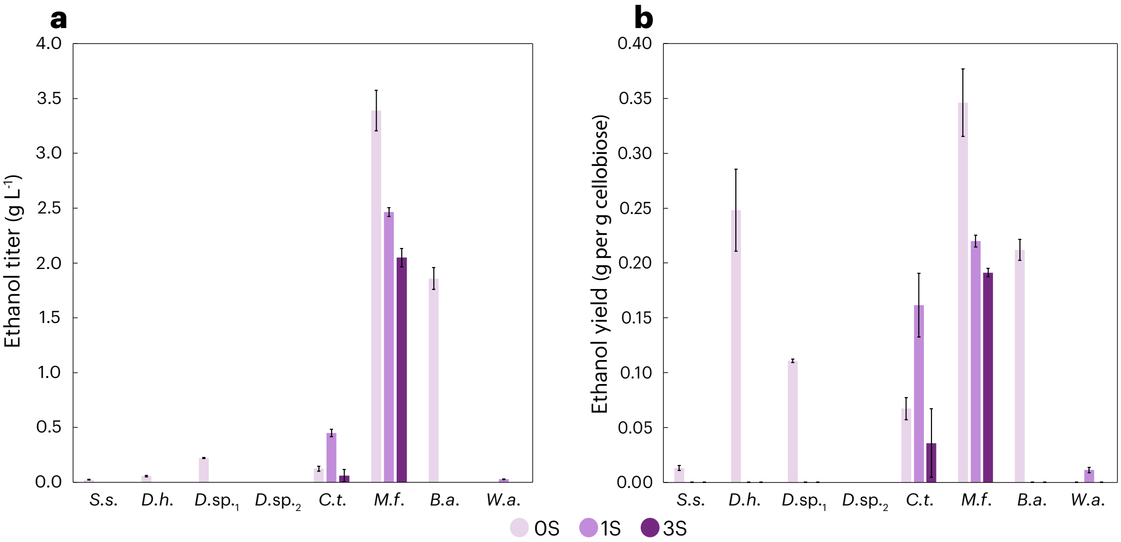


**Fig. S5** Ethanol production of selected strains at increasing salt concentration in ISM minimal media with cellobiose as carbon source (ISMC) after 60 hours of fermentation. (a) Cellobiose titers. (b) Cellobiose yields. All data are shown as mean values of three replicates; error bars represent standard deviation of three replicates.
